# Next-substitution prediction maps protein fitness landscapes

**DOI:** 10.64898/2026.11.28.769825

**Authors:** Trevor Bedford, Rayan Chikhi, Zehui Li, Sanjay Srivatsan

## Abstract

Fitness scores from existing protein language models broadly correlate with experimental measurements from deep mutational scanning. Here, we develop next-substitution prediction as a population genetic training objective for protein language models, using substitutions inferred by ancestral state reconstruction on large phylogenies. We implement this as Pinion, a neural mutation-selection model that weights each possible mutation by its rate and by the Kimura fixation probability of its fitness effect. In Pinion, we co-train the next-substitution objective alongside standard masked language modeling, improving on either objective alone for synthetic lattice proteins and empirical proteins. In training to predict substitutions, Pinion estimates the fitness effect of every potential mutation from each parent sequence, mapping the local fitness landscape around it. In the conserved ribosomal protein S9, most mutations are strongly deleterious and lineages walk a nearly neutral contour below the fitness peak. In Rubisco, Pinion identifies a subset of highly adaptive substitutions and maps the shifting fitness landscape over the evolution of green plants, revealing convergence in fitness effects across 36 independent C3 to C4 transitions. This approach could become a general addition to training protein language models, providing a complementary training signal and calibration to evolutionary outcomes.

*The website holotype.org/posts/pinion/ is the intended reading experience of this paper, providing responsive layout and interactive figures.*

## Introduction

Gould’s classic thought experiment of “replaying the tape of life” emphasized the role of historical contingency in shaping evolutionary outcomes [1]. Yet at the molecular scale, adaptation often follows constrained or repeated paths. Experiments on *β*-lactamase show that natural selection follows a small subset of mutational paths to increased antibiotic resistance [2], and distantly related insects that feed on cardenolide-producing plants have repeatedly evolved the same amino acid changes in ATP*α* [3]. However, repeated functional adaptation does not always involve the same molecular changes. In high-altitude birds, increases in hemoglobin oxygen affinity evolved repeatedly through different amino acid substitutions with effects dependent on genetic background [4]. These observations suggest that evolutionary change may be predictable, but that predictability depends on the genetic and environmental context in which mutations arise.

Fitness landscapes provide a conceptual basis for evolutionary prediction by describing how genetic variation affects fitness in a given environment [5, 6]. Epistasis makes these effects dependent on genetic background, so the same mutation can be favored in one background and disfavored in another [7]. Under a model of successive fixations, the probability of each substitution is proportional to its mutation rate multiplied by its fixation probability, which depends on its selective effect and effective population size [8, 9]. This defines a concrete forecasting task: given a current sequence, assign probabilities to its possible next substitutions. The challenge is to infer context-dependent fitness effects and translate them into next-substitution probabilities.

Protein language models learn patterns of sequence variation and functional constraints from the diversity of naturally occurring proteins [10–12]. In masked language modeling, models learn the conditional probability of an amino acid given its surrounding sequence. The log-odds of a variant residue relative to the reference are commonly used to score mutations, and these scores correlate with functional measurements from deep mutational scanning without requiring experimental labels during training [13, 14]. This success suggests that models trained on sequence variation recover information about the constraints imposed by selection. However, correlation with an experimental phenotype does not establish that model scores are calibrated estimates of selective effects in natural populations [15]. Language models also absorb the mutation process itself, conflating mutation accessibility and selective preference [16, 17]. Connecting these scores to evolutionary forecasts requires separating selection from mutation, a population genetic interpretation of the selective effects and evaluation against substitutions that actually occur.

Extending DASM [16], a neural mutation-selection model of antibody evolution trained on reconstructed phylogenies, we develop a framework grounded in population genetics for next-substitution prediction, by analogy with the next-token prediction used to train language models. We connect context-dependent protein-model scores to scaled selective effects and combine these effects with mutation rates and fixation probabilities to define a next-substitution likelihood. This is normalized over the possible mutations of a parent sequence as in antiGen [18], the whichmut objective of the netam software [19] and Haddox et al [20]. This likelihood provides both a forecasting criterion and a training objective, without requiring experimental fitness labels. Because masked language modeling estimates the same scaled selective effects when sequences are sampled at stationarity [21, 22], the two objectives share one fitness scale and can be co-trained.

We call the resulting model Pinion, a neural mutation-selection model named for the small gear in rack-and-pinion steering, as it turns protein language model scores into the direction of the next substitution. Like DASM, and unlike classical mutation-selection models that fit site-specific fitness to a single alignment [21, 23–25], Pinion learns the fitness effect of every mutation in every genetic background, and it expresses these effects as scaled selection coefficients that can be directly interpreted. Using synthetic lattice proteins, we evaluate recovery of known fitness effects and generalization across evolutionary histories and landscapes. Applications to ribosomal protein S9 and Rubisco demonstrate improved prediction of held-out substitutions and allow us to examine how genetic background shapes selective effects and evolutionary rates.

## Model

Our overall goal is to predict substitutions along evolutionary trajectories. We evaluate models by predicting the next substitution from a parent coding sequence *x*, encoding a protein *a* of *n* amino acids, where a model places a probability distribution *P* (*m*) over the candidate mutations *m*, the single-nucleotide neighbors of the parent sequence (Figure 1). We score the substitution that actually occurred, *m^∗^*, using information gain and top-10% recall. Information gain above uniform baseline is defined as log *P* (*m^∗^ | x*) *−* log(1*/C*) in nats for the observed substitution *m^∗^* against a uniform null over all *C* = 9*n* possible DNA mutation candidates. A gain of *g* nats means the model placed *e^g^* times more probability on the realized substitution than a uniform guess, so that 0 nats is no better than uniform chance and 2.3 nats is a 10-fold concentration of probability. For nonsynonymous substitutions, *P* is renormalized over the parent’s nonsynonymous candidates and compared to a uniform null over that pool. Because *P* is normalized jointly over sites and replacements, information gain scores both where a substitution occurs and which residue it produces. Top-10% recall is the fraction of observed substitutions that fall in the model’s top 10% of candidates. We evaluate each metric on unseen clades from training trees.

**Figure 1.**
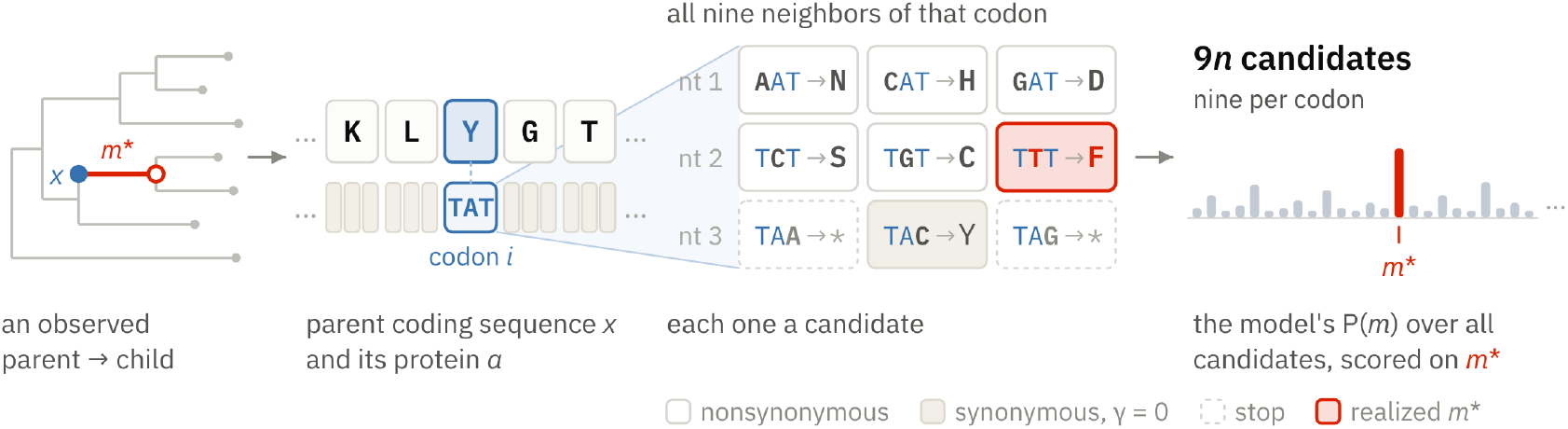
Next-substitution prediction task. The phylogeny holds evolutionary trajectories of proteins represented by their nucleotide sequences and we consider mutations at the level of codons. For an observed parent → child transition, the model places a distribution *P* (*m*) over the 9*n* single-nucleotide candidates *m* of the parent *x* and is scored on the realized substitution *m^∗^*.

We introduce Pinion, a neural mutation-selection model designed around this task (Figure 2). Pinion scores amino acid changes with a protein language model *p_θ_*. When the mutation *m* changes residue *i* of the parent protein *a* from *r* to *v*, its wildtype-marginal log-odds,

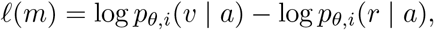

comes from a single forward pass over the unmasked parent [13]. A learned scale *κ* turns these into scaled selection coefficients *γ*(*m*) = *κℓ*(*m*), in the population genetic units of 2*N_e_s*. Each candidate is then weighted by its Kimura fixation probability relative to neutral mutation *ϕ*(*γ*) = *γ/*(1 *− e^−γ^*) [8] and by its rate under a learned, parent-specific mutation spectrum *µ*(*m*) [21, 23]. Normalizing across candidates [18, 19] yields the next-substitution distribution

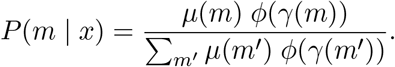

Since each candidate *m* is a mutation of a particular parent *x*, its log-odds *ℓ*(*m*), selection coefficient *γ*(*m*) and mutation rate *µ*(*m*) all depend on *x*. A synonymous mutation has *ℓ*(*m*) = 0 and *γ*(*m*) = 0, and it takes the neutral weight *ϕ*(0) = 1, the limit of *ϕ*(*γ*) as *γ →* 0. Training minimizes the substitution cross-entropy *L*_subst_ = *−* log *P* (*m^∗^ | x*), averaged over observed transitions (see Supporting Results).

**Figure 2.**
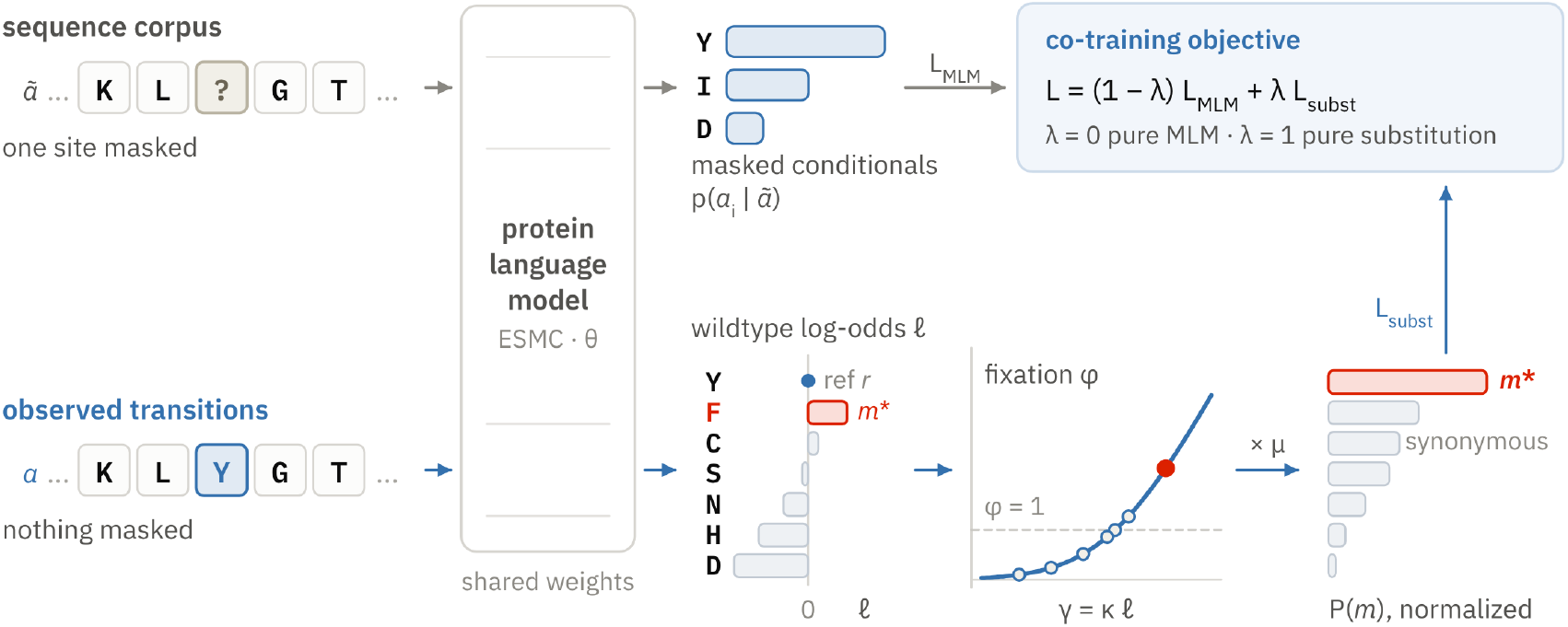
Pinion, a neural mutation-selection model. A protein language model (pLM) is co-trained with masked language modeling on a sequence corpus and a next-substitution objective on observed transitions. The pLM wildtype-marginal log-odds *ℓ* become scaled selection coefficients *γ* = *κℓ*, weighted by the fixation probability *ϕ*(*γ*) and the mutation spectrum *µ*, and normalized into *P* (*m*).

Selection manifests in both the distribution of extant sequences and the substitutions along evolutionary trajectories. In Supporting Results, we demonstrate that with calibration the standard masked language modeling objective recovers scaled selection coefficients, but only when sequences are sampled at equilibrium on a fixed fitness landscape. The substitution objective conditions on each parent and needs no such assumption, so we co-train one protein model on both, *L* = (1 *− λ*) *L*_MLM_ + *λ L*_subst_, where *λ* = 0 gives pure masked language modeling and *λ* = 1 pure substitution training.

## Results

### Recovering known fitness landscapes in lattice proteins

We first test Pinion on synthetic lattice proteins [26, 27], where both the fitness landscape and the evolutionary history are known exactly (Figure S1). We simulate DNA-level evolution with selection for ligand binding and evolve lattice proteins against 950 different ligands, each contributing a phylogeny and 100 independent trajectories, to construct a corpus of 17.1 million training substitutions. We train a small 4.9M parameter transformer from scratch and evaluate on increasingly distant held-out data comprising unseen clades, independent trajectories and new ligands (Figure S2). As a baseline, we train the same model by masked language modeling alone with *λ* = 0, which is sensitive to how the sequence corpus is thinned (Figure S6). Co-training at *λ* = 0.4 on the unthinned corpus raises nonsynonymous information gain over masked language modeling at its best thinning threshold, from 1.2 to 1.9 nats on held-out clades and from 0.7 to 1.1 nats on held-out trajectories (Figure S9). Performance scales with the log of the size of the substitutions corpus (Figure S10) and we recover adaptive dynamics with initial substitutions climbing in fitness and later substitutions circling fitness peaks (Figure S11).

### Purifying selection in ribosomal protein S9

We next apply Pinion to empirical protein evolution by adapting the ESMC 600M protein language base model [28]. We first examine ribosomal protein S9, which is a 130–170 amino acid protein of the small ribosomal subunit. We reconstruct large phylogenies from 5 bacterial phyla, comprising 53,594 taxa and 159,620 training substitutions (see Methods). We first co-train on a broad ESMC rehearsal corpus, where an MLM-only objective with *λ* = 0 stays matched to ESMC base, while adding S9 substitutions improves nonsynonymous information gain on held-out clades (Figure 3A). We then switch to a narrow MLM corpus of just S9 sequences, where co-training with *λ* = 0.5 outperforms either pure-MLM or pure-substitution objectives (Figure 3B). Nonsynonymous information gain peaks for held-out clades at 1 epoch of training (dashed line at 10k steps), after which time memorization of the training data degrades generalization. Comparing co-training with *λ* = 0.5 between corpus types, we observe improved performance on the narrow S9-specific corpus (Figure 3C). We treat this *λ* = 0.5, one epoch, narrow corpus model as our primary model in subsequent analyses.

**Figure 3.**
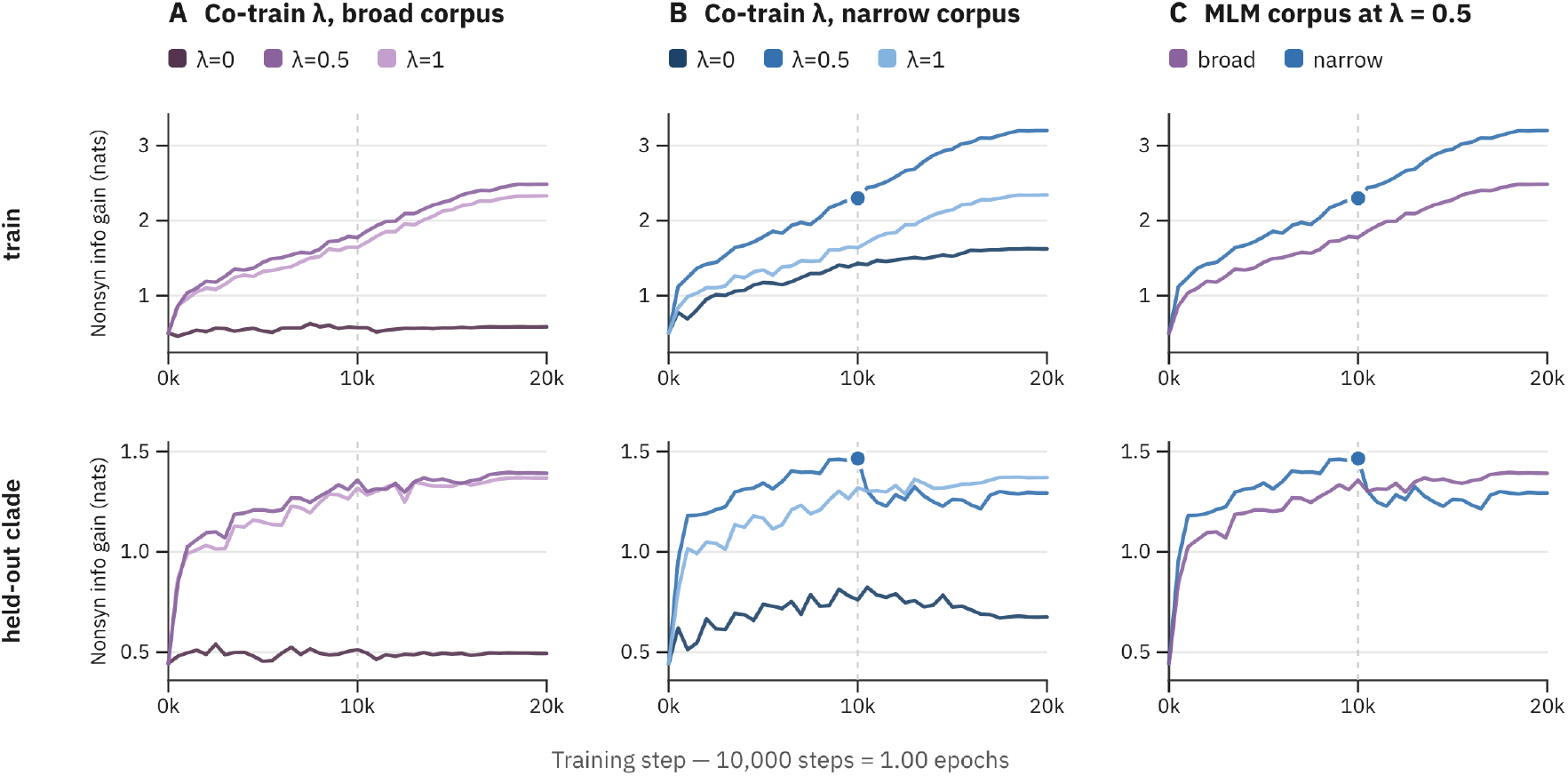
S9 recipe sweep over co-train weight and MLM rehearsal corpus. Each column varies one lever of the co-training recipe, and the rows track nonsynonymous information gain (nats) on training substitutions (top) and on held-out clades (bottom) versus training step, where 20,000 steps is equal to 2.0 epochs and the dashed vertical line at 10,000 steps indicates 1.0 epoch. (A) The co-train mixing weight *λ* swept over 0, 0.5 and 1 with the broad ESMC-Atlas rehearsal corpus. (B) The same *λ* sweep with the narrow S9-specific MLM corpus. (C) The two rehearsal corpora compared directly at *λ* = 0.5, broad in purple and narrow in blue. The blue dot marks the primary recipe of a narrow corpus at *λ* = 0.5 after one epoch.

We find co-training on a narrow S9 MLM corpus along with realized S9 substitutions produces a capable model of S9 evolution. We observe mean information gain for nonsynonymous substitutions of 1.53 nats (Figure 4A) and we find that the top 10% of model candidates represents 73% of realized nonsynonymous substitutions (Figure 4B). We estimate that random mutations are highly deleterious showing a median scaled selection coefficient *γ* of *−*7.96, but with a tail of nearly neutral mutations available (Figure 4C).

**Figure 4.**
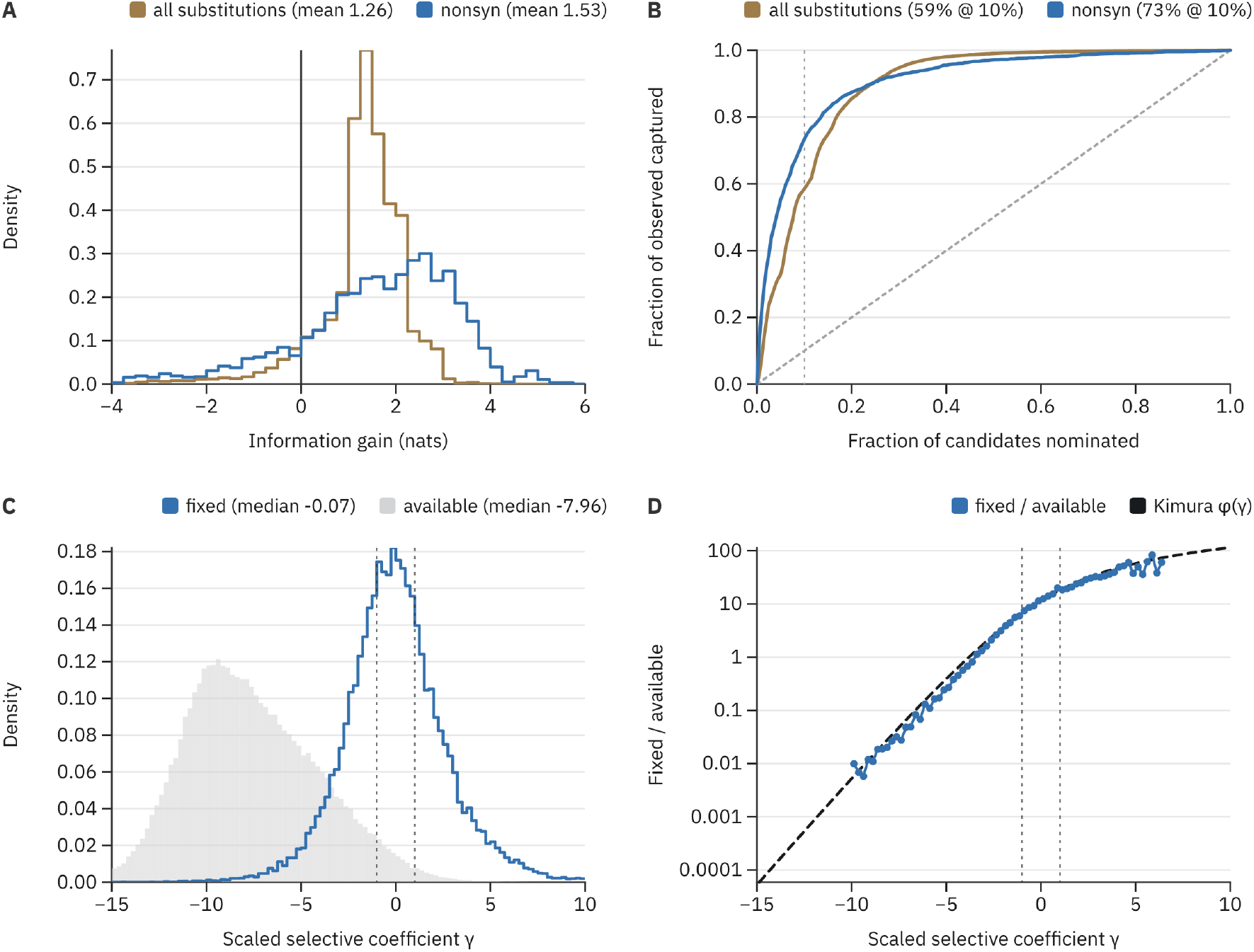
Ribosomal protein S9 substitution forecast and fitness effects. (A) Per-substitution information gain (nats) for all substitutions (brown) and for nonsynonymous substitutions scored against the nonsynonymous candidate pool (blue); zero is the uniform null. (B) Fraction of realized substitutions recovered against the fraction of candidates nominated, versus the random diagonal; the dashed line marks the model’s top 10% of candidates. (C) Distribution of fitness effects measured as scaled selection coefficient *γ* for available mutations (filled) versus realized substitutions (blue). Vertical dotted lines indicate the nearly neutral threshold. (D) Fixation propensity (fixed substitutions / available mutations) versus the Kimura fixation expectation *ϕ*(*γ*). Dotted lines indicate the drift barrier *|γ|* = 1 of near neutrality.

It’s primarily these nearly neutral mutations that fix as substitutions, with a median *γ* of *−*0.07. This fits our understanding of S9 as a conserved protein under strong purifying selection, where evolution occurs along a high fitness ridge and there is no systematic increase or decline of fitness over the phylogeny. The ratio of fixed substitutions to available mutations closely follows the Kimura expectation *ϕ*, with an exponential decay in fixation probability of deleterious mutations and a linear increase for advantageous mutations (Figure 4D).

We use this learned model to interrogate molecular evolution of S9 (Figure 5). S9 evolution in Actinomycetota follows a nearly neutral walk along a consistent fitness contour that lies 25 *γ* below its peak (Figure 5A). This 25 *γ* reduction is expected from a balance in which selection pulls uphill towards the single genotype at the peak, while drift spreads lineages across the far more numerous genotypes below [22]. The median tip has 115 amino acid sites at peak and 13 off peak, with these off-peak sites on average 1.86 *γ* below optimum (Figure 5B, C). Evolution proceeds by flipping one of the 115 peak sites off or one of the 13 off-peak sites back on at roughly equal rates, so that fixed substitutions are as often beneficial as deleterious (Figure 4C). At any given moment roughly 50 amino acid changes are allowed, about half of them reachable by a single nucleotide change, where allowed changes are those with *γ > −*1. Each fixation opens an average of 0.95 allowed changes at other sites, but closes 0.92 allowed changes to keep a dynamic equilibrium. These fixation-driven openings and closings are geometrically distributed (Figure 5D). These epistatic shifts tend to be close in 3D distance (Figure 5E), and 20 of the 25 strongest epistatic couplings are structural contacts, compared to 2.8% of site pairs overall (Figure 5F).

**Figure 5.**
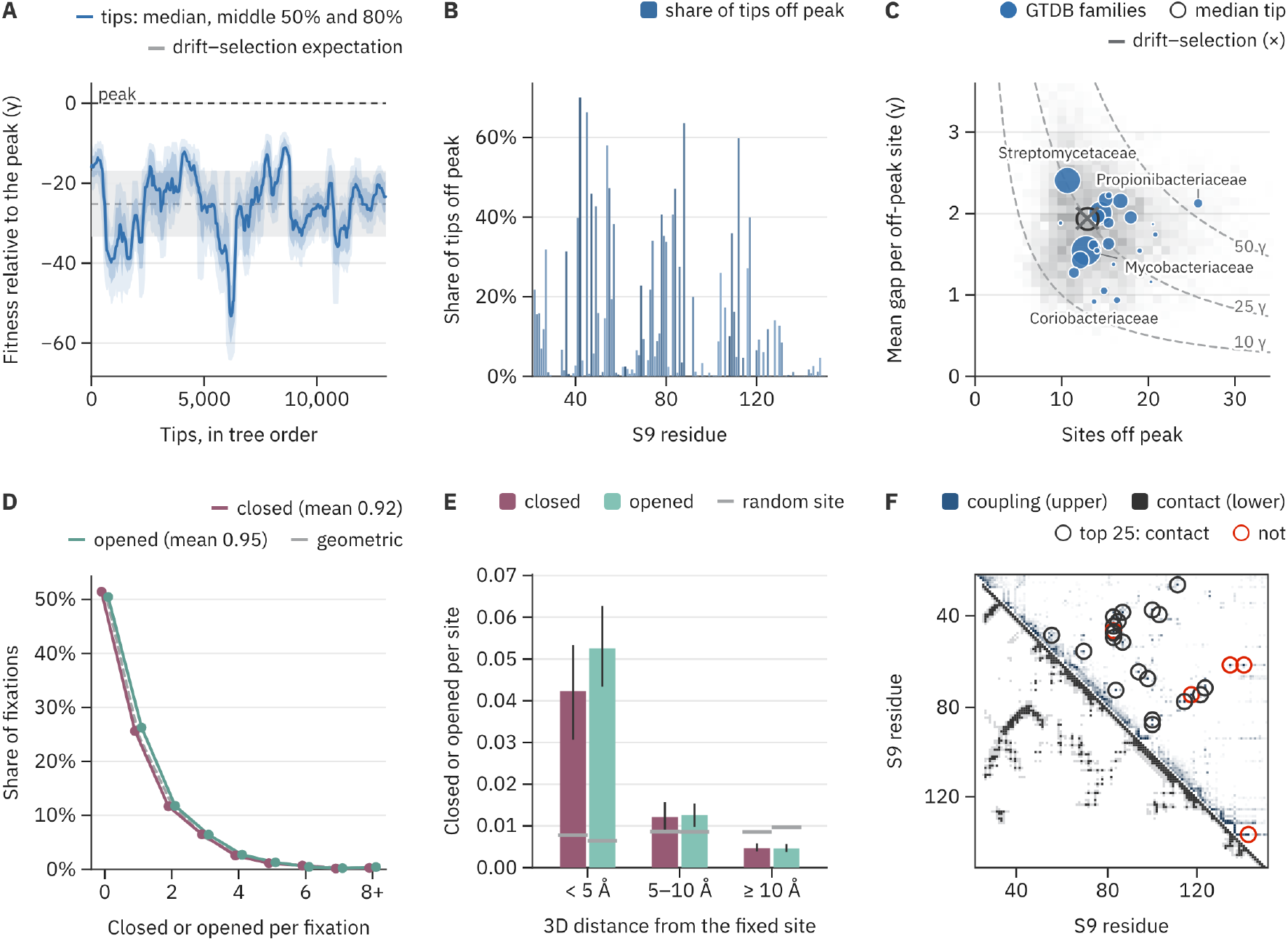
Molecular evolution of S9 in Actinomycetota. (A) Fitness relative to the peak for 13,065 tips in tree order (blue) against the drift-selection expectation (gray). (B) Share of tips off peak at each site, with residues numbered as in *Mycobacterium smegmatis*, shaded by the mean gap when off. (C) Total fitness gap from peak split into the number of sites off peak and their mean gap, for all tips (gray density) and GTDB families with at least 30 tips (blue, sized by tips). Dashed curves mark equal altitude, the ring the median tip and the cross the drift-selection expectation. (D) Share of 3129 single-substitution fixations that close (mauve) or open (teal) a given number of allowed changes at other sites, where allowed changes are those with *γ > −*1. This is compared to a geometric distribution (dashed gray). (E) Allowed changes closed (mauve) and opened (teal) per unchanged site and fixation by 3D distance from the fixed site in 8FR8 , against sites placed by a random other site (gray). (F) Coupling between sites estimated from fixations (upper triangle) against 8FR8 contacts within 5 Å (lower), numbered as in B. Circles mark the 25 strongest couplings at least six residues apart, black when the pair is in contact.

### Context-dependent adaptive evolution in Rubisco

We repeat the primary Pinion analysis on the Rubisco large subunit rbcL, co-training on taxon sequences and reconstructed substitutions across a Viridiplantae phylogeny of 53,934 green plant taxa comprising 155,173 training substitutions. Tested against held-out clades across the Rubisco phylogeny, the co-trained model recovers 2.40 nats of nonsynonymous information gain, assigning realized substitutions about 11 times the probability they would have under a uniform baseline (Figure 6A). Pinion nominates the realized substitution within its top 10% of candidates for 83% of nonsynonymous substitutions (Figure 6B).

**Figure 6.**
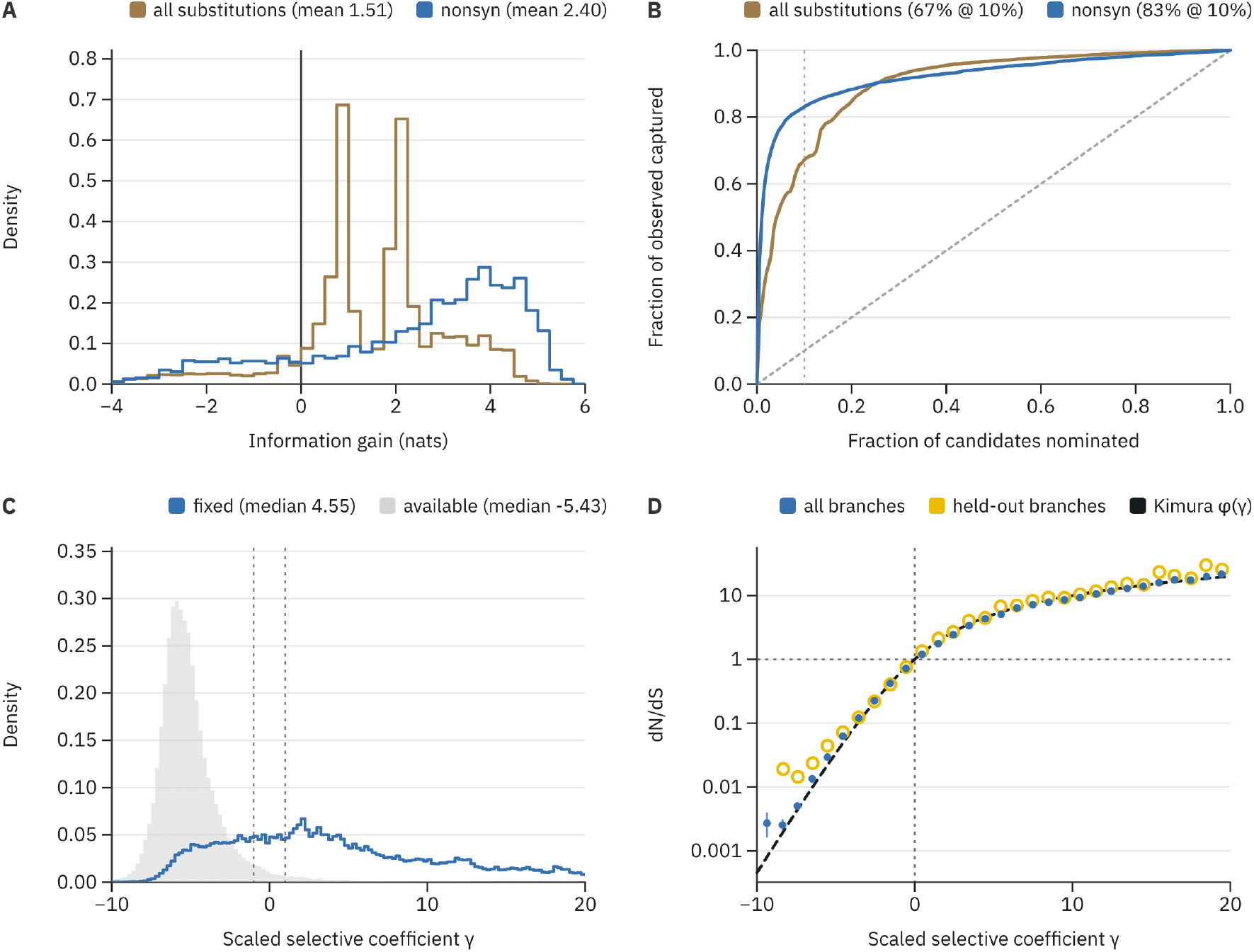
Rubisco large subunit rbcL substitution forecast and fitness effects. (A) Per-substitution information gain (nats) for all substitutions (brown) and for nonsynonymous substitutions scored against the nonsynonymous candidate pool (blue); zero is the uniform null. (B) Fraction of realized substitutions recovered against the fraction of candidates nominated, versus the random diagonal; the dashed line marks the model’s top 10% of candidates. (C) Distribution of fitness effects measured as scaled selection coefficient *γ* for available mutations (filled) versus realized substitutions (blue). (D) dN/dS of nonsynonymous substitutions per unit-*γ* class. Blue points are all branches, with 95% family-bootstrap CIs; yellow rings are held-out branches. The dashed curve is the Kimura fixation probability *ϕ*(*γ*), unscaled. The dotted line at 1 is the synonymous rate.

Most available mutations are deleterious with a median *γ* of *−*5.43 (Figure 6C). However, where S9 walks a contour, Rubisco steps uphill, with fixed substitutions showing a median *γ* of 4.55 and 34% of substitutions with *γ >* 10.

Because synonymous mutations are defined to not change fitness and thus have *γ*(*m*) = 0 and *ϕ*(0) = 1, Pinion predicts that a nonsynonymous mutation with scaled selection coefficient *γ* substitutes at *ϕ*(*γ*) times the rate of a synonymous mutation. Thus, for mutations at a given *γ*, the model predicts a dN/dS ratio of *ϕ*(*γ*) [29]. We test this by binning nonsynonymous candidates based on *γ* and comparing the substitutions observed in each bin to the number expected based on mutation rates and neutrality (Figure 6D). We find that dN/dS follows *ϕ*(*γ*) without rescaling, from 0.003 at *−*10 *≤ γ < −*9, to 0.90 at *−*1 *≤ γ <* 1, to 34 at *γ ≥* 25.

Gene-wide dN/dS then follows by averaging *ϕ* over the distribution of fitness effects [30]. With *N* (*x*) as the set of nonsynonymous single-nucleotide mutations available from parent *x*,

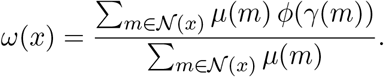

This explains how fixed substitutions can have a positive median *γ* while dN/dS remains low. Only 2.0% of available nonsynonymous mutations have *γ >* 0, but because *ϕ* is large for these mutations, this 2.0% accounts for 67% of realized nonsynonymous substitutions. The model predicts a gene-wide dN/dS of 0.129 against an empirical dN/dS of 0.130. Codon models of rbcL show the same pattern, with gene-wide dN/dS well below 1 alongside a small class of sites under positive selection in most land-plant lineages [31].

This agreement extends across the tree. We cut the phylogeny into 886 disjoint tiles of adjacent branches, each with at least 200 synonymous substitutions, and compare each tile’s empirical dN/dS to the model’s expectation from *ω*(*x*) at its parent nodes (Figure 7A). We find that empirical and model dN/dS closely correlate across tiles (Spearman *ρ* = 0.81 with 95% CI 0.76–0.84 from bootstrapping plant families). Pooled within major clades, empirical dN/dS is 0.050 in chlorophytes (model 0.061) and 0.197 in angiosperms (model 0.188).

**Figure 7.**
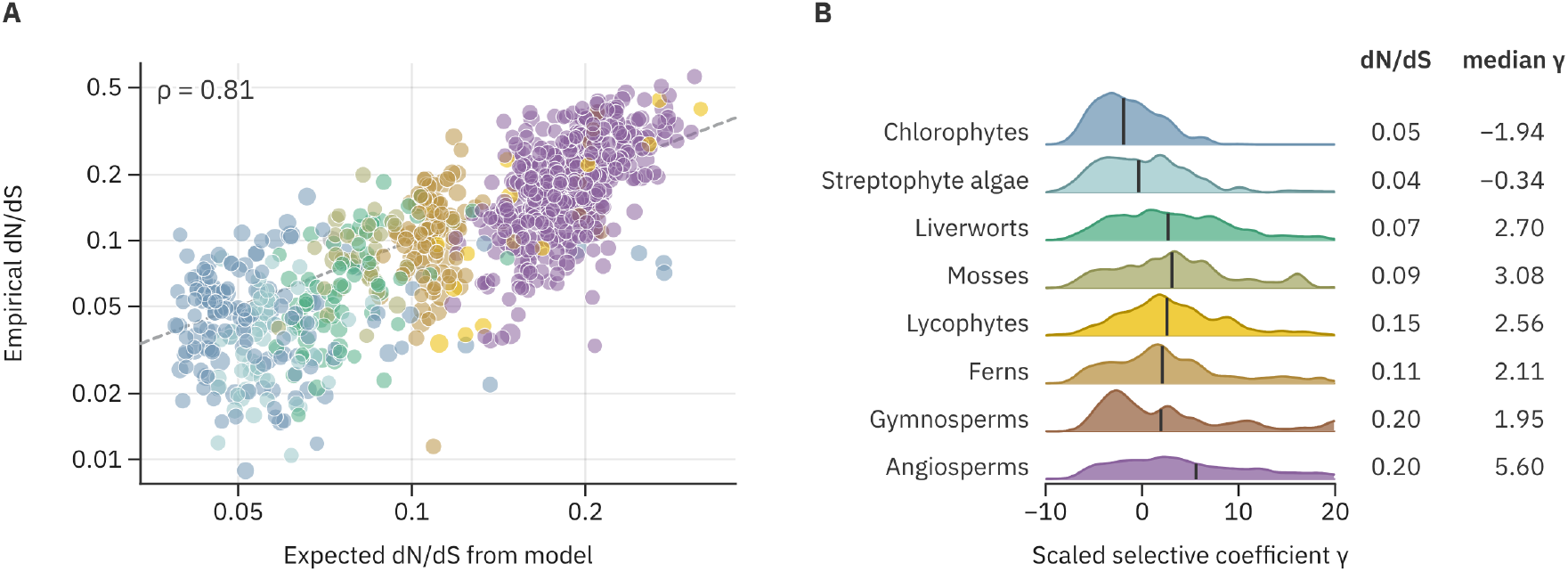
Rubisco dN/dS across the tree. (A) The empirical dN/dS of 886 disjoint tree tiles against the model’s expectation from their nodes’ fitness-effect distributions. Each tile closes at 200 or more synonymous changes and dot area is proportional to its synonymous changes. Dots are colored by major clade as in (B), and the dashed line is 1:1. (B) Distribution of scaled selection coefficient *γ* for realized nonsynonymous substitutions within each major clade with black ticks marking medians. Alongside are each clade’s empirical dN/dS and median *γ*.

Adaptive substitution also varies across the tree (Figure 7B). Algal clades show less adaptive evolution, with median *γ* of *−*1.94 and 22% of substitutions adaptive (*γ >* 1) in chlorophytes and *−*0.34 and 43% in streptophyte algae. Every land-plant clade has a positive median *γ* (1.95 to 5.60) and a majority of adaptive substitutions (54% to 71%), while dN/dS remains well below 1 throughout (0.067 to 0.201). Angiosperms show the largest degree of positive selection with median *γ* of 5.60 and 71% of substitutions adaptive. This adaptive signal depends on genetic background. If we compare to a context-free model, median *γ* falls to between *−*2.64 and 0.23 and the adaptive share to between 18% and 38%.

Accounting for genetic background increases nonsynonymous information gain by 0.68 nats compared to a context-free model with fixed per-site preferences (see Methods). The context-free model also fails to capture variation in dN/dS across the tree (Spearman *ρ* = *−*0.04). This indicates that context matters and individual substitutions reshape fitness effects at other sites, with A228S as one example (Figure 8A). Across 13,269 confidently reconstructed single-substitution branches, sites within 5 Å of the substitution in the spinach Rubisco structure carry 46% of the shift in fitness effects, compared with 4% when substitutions are permuted across branches (Figure 8B). Much of this comes from immediate sequence neighbors, but non-local structural contacts still carry 11% of the shift, compared with 2% under permutation.

**Figure 8.**
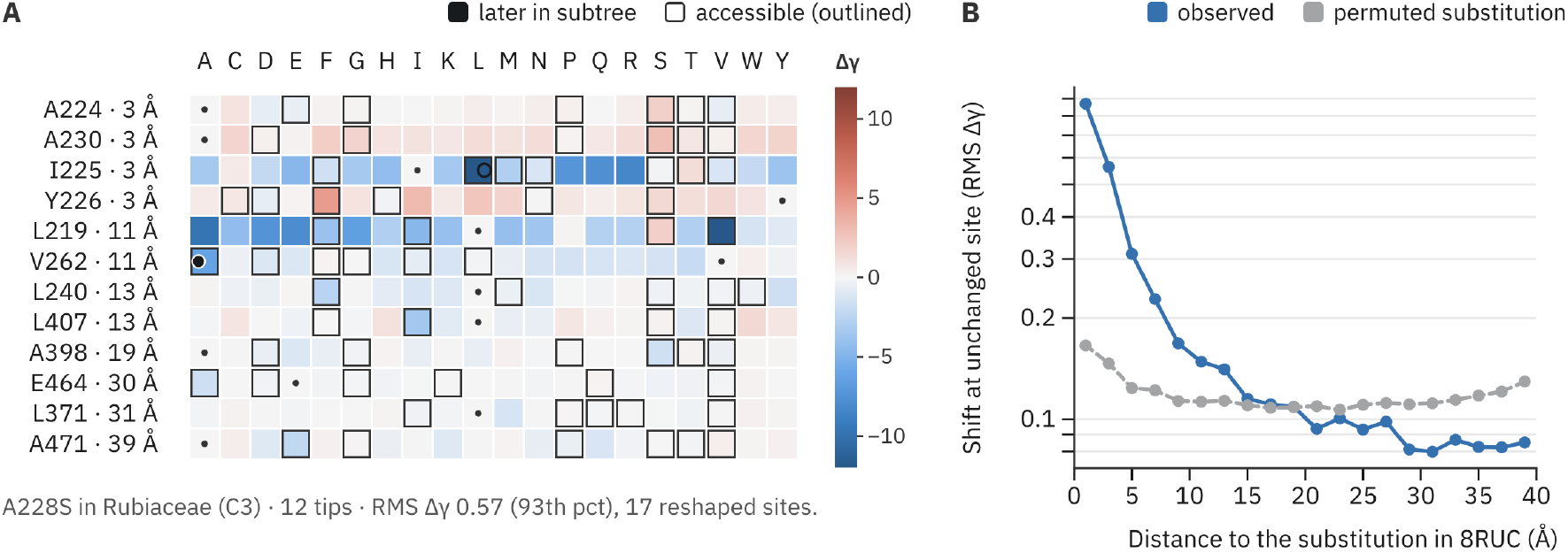
Single substitutions reshape fitness effects at structurally nearby sites. (A) In an example single substitution, A228S, the shift Δ*γ* = *γ*_child_ − *γ*_parent_ at its 12 most-reshaped unchanged sites, ordered by their distance to the substitution in 8RUC . Outlined cells are reachable by a single nucleotide change. Small black dots mark the reference residue, filled dots later occurrences in the subtree and hollow dots occurrences in the sister lineage. (B) Mean shift at unchanged sites (RMS Δ*γ*) against the minimum heavy-atom distance to the substitution in spinach Rubisco (PDB 8RUC). Shown in 2 Å bins over 13,269 confident single-substitution branches, against a permuted-substitution null.

Over many substitutions these shifts accumulate, so the terrain around a lineage changes as it moves. To view this across the whole tree, we represent each node’s terrain by its fitness profile, the fitness effect of every amino acid at each of 475 sites. Projecting these profiles onto their first two principal components places nodes with similar terrain close together (Figure 9A). We find that the terrain shifts over the course of green plant evolution, with major clades occupying distinct regions of the landscape. The first two principal components capture 39% of the variance in fitness effects across phylogeny nodes and clade membership accounts for 75% of the variation along these two components.

**Figure 9.**
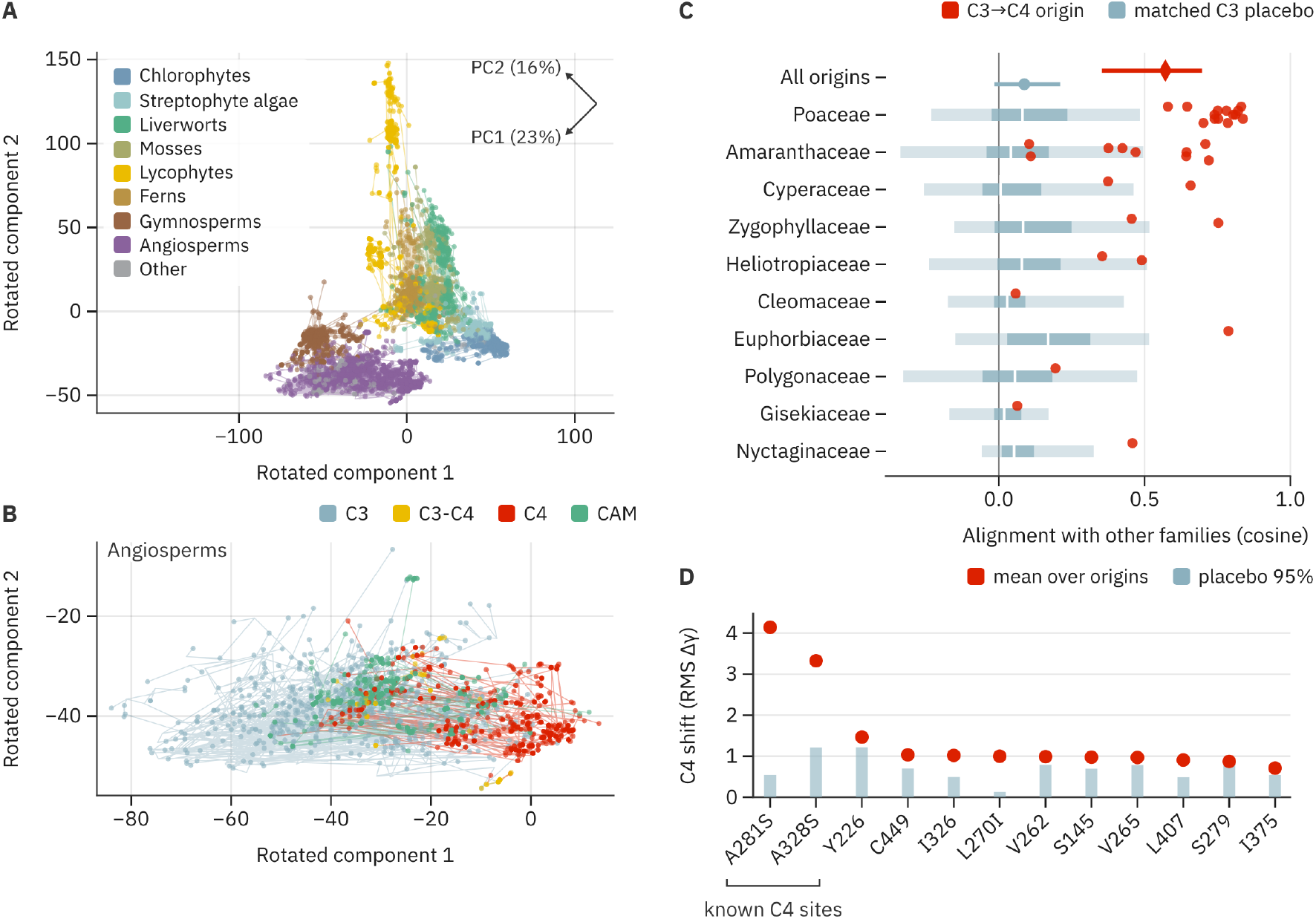
Shifts in fitness profiles across the Rubisco tree and at C3*→*C4 transitions. (A) Fitness profiles across the tree embedded by PCA. Each node’s fitness profile over 475 confident sites *×* 20 amino acids is projected onto the first two principal components, for a clade- and pathway-balanced sample of nodes colored by clade (see Methods). The plane is rotated 135° so the tree fits the panel, with both axes on one scale, and the compass shows the PC1 and PC2 directions with the variance each captures. Lines join each node to its nearest sampled ancestor. (B) Fitness profiles for angiosperms alone. The same plane is colored by photosynthetic pathway, so C3*→*C4 transitions show as changes in branch color. (C) Convergence of C3*→*C4 shifts. Each point is one of 36 independent origins in 10 families, placed at the cosine between its shift in fitness profile (from the last non-C4 ancestor to its internal C4 nodes) and the mean shift of origins in other families. Blue bands show matched C3 placebo branches (light, 5–95%; dark, 25–75%), and the top row gives the mean over origins against the placebo sets. (D) Sites with the largest mean shift across C4 origins. Points show the RMS shift over amino acids at each site, averaged across origins with each family weighted equally. Bars run to the 95th percentile of the same statistic for matched placebo branches.

A clear pattern in these shifts is convergence after transitions from C3 to C4 photosynthesis (Figure 9B). Across 36 independent C4 origins in 10 families, the profile shift at each origin points in the same direction as the mean shift across families with mean cosine similarity of 0.57 (95% CI 0.35–0.70) compared with 0.09 for matched C3 placebo branches (Figure 9C). We observe positive cosine alignment for 34 of 36 origins. Convergence holds at sites that kept their ancestral residue (mean cosine similarity 0.54), so it does not simply reflect shared substitutions. The mean shift across C4 origins is largest at the known C4 substitutions A281S and A328S [32, 33], which arose in 29 and 21 of the 36 origins respectively (Figure 9D). Across C4 origins, fitness effects at site 281 shift by about 4 units of *γ* per amino acid in a consistent direction, compared with 0.5 for the 95th percentile of placebo branches.

### Model performance comparison

We compare the primary Pinion models for S9 and Rubisco with a context-free baseline, ablated models and antiGen [18] in Table 1. The antiGen transformer model directly predicts logits of next amino acid substitutions based on parent sequence rather than operating through fitness comparisons. Because antiGen operates purely with amino acids

**Table 1.** Next-substitution prediction in amino acid space. Each realized substitution is scored against all 19*n* single amino acid changes available from its parent amino acid sequence *a* evaluated on held-out clades. Information gain is measured relative to the uniform null and recall@10% is the fraction of substitutions ranked within the top 10% of candidates. Parentheses give 95% confidence intervals.

| **Protein** | **Model** | **AA-space info gain** | **AA-space recall@10%** |
|---|---|---|---|
| S9 | Context-free model | 2.09 (1.95–2.21) | 90% (87%–92%) |
|  | Pinion at 1 epoch | 2.72 (2.55–2.88) | 94% (91%–96%) |
|  | Pinion pure subst *λ* = 1 | 2.57 (2.41–2.72) | 93% (90%–95%) |
|  | Pinion AA-space training | 2.51 (2.32–2.67) | 91% (87%–94%) |
|  | antiGen at 32 epochs | 2.13 (1.97–2.27) | 85% (82%–88%) |
|  | antiGen at 64 epochs | 2.21 (2.04–2.38) | 87% (83%–90%) |
| Rubisco | Context-free model | 2.91 (2.78–3.03) | 92% (90%–94%) |
|  | Pinion at 1 epoch | 3.59 (3.41–3.76) | 92% (91%–94%) |
|  | Pinion pure subst *λ* = 1 | 3.52 (3.33–3.69) | 92% (90%–94%) |
|  | Pinion AA-space training | 3.52 (3.33–3.69) | 91% (90%–93%) |
|  | antiGen at 32 epochs | 3.28 (3.07–3.46) | 91% (88%–93%) |
|  | antiGen at 64 epochs | 3.38 (3.17–3.56) | 91% (89%–93%) |
| Spike | Context-free model | 2.48 (2.37–2.59) | 91% (90%–92%) |
|  | Pinion at 1 epoch | 2.82 (2.67–2.97) | 93% (92%–94%) |
|  | Pinion pure subst *λ* = 1 | 2.79 (2.65–2.93) | 93% (91%–94%) |
|  | Pinion AA-space training | 2.90 (2.75–3.05) | 94% (92%–95%) |
|  | antiGen at 32 epochs | 2.76 (2.55–2.95) | 93% (90%–94%) |
|  | antiGen at 64 epochs | 2.82 (2.61–3.02) | 93% (92%–95%) |

we convert our predictions to AA-space and predict the probability of observing each of the 19*n* amino acid mutations on top of a parent amino acid sequence *a*. We compare to antiGen trained at the published 32 epochs as well as 64 epochs as we saw continued improvement in performance on held-out clades with longer training. Pinion outperforms antiGen by 0.51 nats of information gain for S9 and 0.21 nats for Rubisco. We also compare directly on SARS-CoV-2 spike S1 with a large phylogeny of *∼*2.2 million taxa and 154,268 substitutions to train both Pinion and antiGen, finding equivalent performance in the two models.

The context-free model of per-site preferences (see Methods) comes close to Pinion and matches or exceeds antiGen on top-10% recall, but trails both on information gain. It is a site-wise mutation-selection model in the classical form [21, 25], with one amino acid fitness profile per site shared across the tree. Across models, recall varies much less than information gain, where for Rubisco, every model ranks 91–92% of realized substitutions in its top 10%, while information gain ranges from 2.91 to 3.59 nats. The 0.68-nat gap between the context-free model and Pinion means Pinion assigns the realized substitution about twice the probability. Per-site preferences are thus enough to place most realized substitutions among a site’s tolerated changes, and what separates the models is how much probability they concentrate on the substitution that actually occurs.

Beyond model size and pretraining, Pinion differs from antiGen in three ways. First, it co-trains with the *L*_MLM_ objective rather than solely training under a substitution-based objective. Moving the primary Pinion model to a pure substitution objective changes AA-space information gain by *−*0.15 nats for S9, *−*0.07 nats for Rubisco and *−*0.03 nats for SARS-CoV-2 spike. This suggests an effect from the degree of adaptation and non-equilibrium dynamics where including MLM signal is more beneficial for proteins under more purifying selection. Second, Pinion is formulated in DNA-space, which constrains single-step mutations by the genetic code and allows estimation of nucleotide mutation rate differences. We find that an ablated model trained in amino acid space has lower AA-space information gain for S9 (*−*0.21 nats) and Rubisco (*−*0.07 nats), but higher information gain for SARS-CoV-2 spike (+0.08 nats).

Third, Pinion weights each mutation by its Kimura fixation probability, which suits long timescales, where a substitution on a reconstructed phylogeny must both arise and fix. antiGen omits a fixation law, a reasonable choice for densely sampled viral phylogenies in which many branches carry mutations that have not yet fixed, and DASM likewise uses a non-Kimura selection factor (Table 2). In an ablation replacing the Kimura fixation law with log-linear selection, *P* (*m | x*) *∝ µ*(*m*) *e^κℓ^*^(^*^m^*^)^, AA-space information gain matched or slightly exceeded the primary model’s (+0.03 nats for S9 and +0.02 nats for Rubisco). The fixation law therefore matters for interpreting *γ* in units of 2*N_e_s* rather than for prediction.

**Table 2.** Neural models trained on phylogenetic data. The + whichmut column describes a DASM-style selection model trained with netam’s whichmut objective. A dash indicates that a component is not used or not represented separately. The ‘wiggle’ selection factor is *f* (*z*) = *e*^0.3(*z*−1)^ when *z <* 1 and *f* (*z*) = *z*^0.3^ when *z ≥* 1.

|  | **Pinion** | **DASM** | + **whichmut** | **antiGen** | **PEINT** |
|---|---|---|---|---|---|
| Training examples | Substitutions | Parent-child pairs | Substitutions | Substitutions | Sequence pairs |
| Prediction target | Next nucleotide substitution | Child codons, including unchanged | Next nucleotide substitution | Next amino acid change, including gaps | Full protein sequence |
| Evolutionary distance | — | Fitted per pair | — | — | Model input |
| Mutation component | Jointly learned spectrum | Separately fit; held fixed | Separately fit; held fixed | — | — |
| Selection component | Kimura *ϕ*(*κℓ*) | ‘Wiggle’ *f*(*z*) | ‘Wiggle’ *f*(*z*) | — | — |
| MLM co-training | Yes | — | — | — | Yes |

Beyond performance comparisons, our direct representation of fitness allows for biological investigation of fitness landscapes (as seen with S9 and Rubisco above) whereas antiGen predicts next substitutions without allowing interrogation of fitness effects.

## Discussion

Here, we present an approach to training protein language models on substitutions occurring over evolutionary time. Like DASM [16, 20], Pinion is a mutation-selection model of codon substitution [21, 23–25] in which a neural network supplies the selective effects. In Pinion, the selective effects are the scaled log-odds of a co-trained protein language model. Like the classical models, it weights each mutation by its rate and its Kimura fixation probability, and so assumes weak mutation, in which each substitution fixes before the next arises [9]. This assumption may fail in large, rapidly adapting populations where beneficial mutations compete [34]. Classical mutation-selection models give each site a fixed amino acid fitness profile that is shared across the whole tree, and their extensions couple sites only through protein structure or pairwise potentials [35,36]. Neural mutation-selection models such as DASM and Pinion instead learn a function that maps sequence to landscape, so a single network scores every possible mutation in any genetic background, including backgrounds never seen in training, such as held-out clades.

DASM [16, 20] and antiGen [18] also learn from reconstructed evolutionary histories of antibodies and viruses, but Pinion differs in expressing selection in population genetic units through the fixation probability and in co-training with masked language modeling. As such models multiply, we recommend comparing them by information gain on held-out substitutions. Information gain is the log probability of the realized substitution relative to a uniform null, or log *P* (*m^∗^ | x*) *−* log(1*/C*). This is a strictly proper scoring rule whose expected value is highest only when predicted probabilities match the true distribution [37]. It is the held-out counterpart of the training loss, much as perplexity is for language models, and rewards proper model calibration. Rank-based metrics such as top-10% recall ignore calibration and saturate quickly. Once most realized substitutions fall within a model’s top 10% of candidates (Table 1), recall cannot reward concentrating probability on the substitution that actually occurs. Looking forwards, a shared set of held-out substitutions could serve evolutionary prediction as ProteinGym serves deep mutational scanning [14].

Next-substitution prediction gives protein language models a training signal that complements masked language modeling, and co-training outperformed either objective alone in both lattice proteins and S9 (Figure S8, Figure 3). Interpreting masked language model scores as fitness assumes that sequences are sampled from the stationary distribution on a fixed fitness landscape (see Supporting Results and [15]). By conditioning on each parent sequence, the substitution objective doesn’t require stationarity and permits training on sequences actively climbing in fitness (Figure S11). Unlike masked language modeling, substitution training also does not require thinning, as closely related sequences add short, well-resolved branches rather than redundant samples (Figure S9). However, substitution training depends on accurate phylogenetic reconstruction, and long branches with multiple hits will necessarily be an imperfect proxy. Phylogenies can be built from existing collections of coding sequences, so substitution training draws additional signal from data already in hand. We expect that protein and genome foundation models could benefit from adding it alongside their standard language modeling objectives.

Training on substitutions calibrates protein language model scores, yielding scaled fitness effects in the natural population genetic units of *γ* = 2*N_e_s* for every available mutation and every realized substitution. In Rubisco, substitution rates within each *γ* class follow the Kimura expectation *ϕ*(*γ*) without rescaling and the model’s expected dN/dS tracks empirical dN/dS across the tree (Figure 6, Figure 7). The dN/dS metric has long been a simple measure of natural selection during molecular evolution. However, dN/dS below 1 can easily conceal a mixture of purifying and positive selection where most available mutations are deleterious but many fixations are advantageous [38]. From any Rubisco sequence most directions lead downhill, yet most steps taken are among the few that lead uphill. Rubisco’s dN/dS is 0.13, but the 2.0% of available nonsynonymous mutations with *γ >* 0 account for 67% of realized nonsynonymous substitutions (Figure 6, Figure 7). Pinion resolves this mixture, giving a site-specific and context-specific measure of fitness effects where dN/dS gives a single average.

These calibrated fitness effects in turn allow evolutionary prediction, with Pinion predicting next substitutions in held-out clades (Figure 4, Figure 6, Table 1). However, because our trees are sampled at a single time point, substitutions occurring repeatedly between training and held-out test clades can inform predictions across the split, so this evaluation tests generalization across contemporaneous lineages rather than forecasting forward in time. Future work should test forward-in-time prediction in application areas including pathogen surveillance of viruses such as seasonal influenza and SARS-CoV-2, antibiotic resistance evolution and antibody affinity maturation.

Pinion also serves as an evolutionary microscope, showing how fitness effects change across a phylogeny. On a fixed landscape at equilibrium, uphill and downhill substitutions balance [39], and a context-free model with one fitness profile per site finds little adaptive evolution in Rubisco. With genetic background included, most fixed substitutions in land plants are adaptive, consistent with lineages tracking a landscape that shifts beneath them. These shifts bear on the question of predictability and contingency raised at the outset [1]. Across 36 independent C3 to C4 origins in 10 families, Rubisco landscapes shifted in a shared direction, including at sites that kept their ancestral residue (Figure 9). Predictability may therefore extend beyond repeated substitutions to repeated changes in the landscape that selects them. Because Pinion sees only sequence, it cannot separate shifts caused by genetic background from those caused by environment, such as the move to C4 photosynthesis. Future variants could condition fitness on environment directly, for example on photosynthetic pathway, temperature or host.

More broadly, evolution has tested mutations across countless genetic backgrounds and environments for billions of years, leaving a record only of those that fixed. Models trained on this record at scale and conditioned on environment could chart the space that life has explored, and predict how fitness landscapes shift with each new mutation and each change in environment.

## Methods

### Ribosomal protein S9 phylogenies

We downloaded all NCBI RefSeq [40] genome assemblies from five bacterial phyla (Actinomycetota, Bacillota, Bacteroidota, Cyanobacteriota and Pseudomonadota) using the NCBI Datasets command-line tool [41]. The 120 bacterial marker genes of GTDB (bac120) were identified using GTDB-Tk [42] version 2.6.1, subcommand identify , reference data r226 [43], which runs Prodigal version 2.6.3 [44] internally. In total 450,770 assemblies had at least one bac120 marker. We retained the nucleotide coding sequences of ribosomal protein S9 (Pfam PF00380.20 [45]), keeping one copy per genome. When several copies were found, the one closest in length to the median single-copy length was kept. This yielded 2475 sequences for Cyanobacteriota, 22,574 for Bacteroidota, 53,232 for Actinomycetota, 122,009 for Bacillota and 248,781 for Pseudomonadota. Sequences were translated and aligned to the PF00380.20 profile HMM using hmmalign from HMMER version 3.4 [46].

A tree was then inferred using VeryFastTree version 4.0.5 [47] with parameter -lg . Full-length proteins were aligned using FAMSA version 2.4.1 [48] and back-translated into a codon alignment. Columns occupied by fewer than 2% of sequences were removed. Ancestral sequences were inferred using TreeTime version 0.12.1 [49], and each tree was exported using Augur version 34.1.4 [50] in the Auspice JSON format of Nextstrain [51] with its root sequence and per-branch nucleotide mutations.

We capped each internal node at four leaf children, so that large polytomies (nodes with many children) do not dominate the training data. Subtrees of at most 20 tips were pruned when their stem branch had a divergence greater than 1.0 expected amino acid substitutions per site, or carried point substitutions in more than 20% of gene positions. Since VeryFastTree leaves an arbitrary root, each tree was rerooted on the edge that best separates the basal lineages of its phylum from the crown lineages in the GTDB r226 species tree, with tips mapped to GTDB species representatives by genome accession. The final S9 trees contain 53,594 tips (1112 to 21,818 per phylum).

### Rubisco large subunit phylogeny

The Rubisco rbcL dataset follows the S9 procedure above, with the following differences. Sequences were retrieved from NCBI Nucleotide [52] (query rbcL[Gene Name] AND txid33090[Organism:exp] , 2026-10-09, 332,600 records) and the annotated rbcL CDS was extracted from each record (326,483 candidates). We kept complete and near-complete sequences (*≥* 90% coverage of spinach rbcL NP_054944.1 ), masked 1902 codons with reviewed frame-shifting read errors, collapsed identical sequences within a species and manually excluded 222 misplaced, chimeric, misidentified or contaminated sequences, which yielded 61,193 sequences.

Codon alignment (FAMSA version 2.4.1) was performed as for S9, but with a 0.1% occupancy floor instead of 2%, to retain more insertions. The tree was inferred from the 492-codon alignment rather than from proteins, as rbcL is much less divergent than S9. Furthermore, as rbcL alone misplaces parts of the Panicoideae, Chenopodiaceae and Cyperaceae backbones, the tree was constrained to 36 splits from published phylogenies.

IQ-TREE version 3.1.4 [53] was used with parameters -m GTR+F+G4 -fast from a VeryFastTree starting tree, then the tree was rooted between Chlorophyta and Streptophyta. In TreeTime version 0.12.1, terminal gaps were treated as missing data at ends annotated as partial, and as gaps elsewhere. Finally, each tip was labeled C3, C4, C3-C4 or CAM from published rule tables [54–57], and pathways at internal nodes were reconstructed with the discrete traits model of TreeTime via Augur.

As with S9, we capped each internal node at four leaf children. The rbcL tree contains 53,934 tips.

### SARS-CoV-2 spike phylogeny

We used the Viridian curated SARS-CoV-2 phylogeny [58], a mutation-annotated tree of 4,471,579 SARS-CoV-2 genomes collected between 2020 and 2024, restricted to the spike S1 region of 685 amino acids. Node sequences were reconstructed from the tree’s mutations using matUtils version 0.6.6 [59]. As with S9 and rbcL, we capped each internal node at four leaf children, which left 2,245,309 tips.

### Substitutions

We converted each tree into substitution records, each record pairing a parent node’s coding sequence with one observed single-nucleotide substitution on the branch to one of its children. Because the order of substitutions along a branch is unknown, a branch with several substitutions yields one record per substitution, each scored against the same parent. We dropped insertions and deletions, observed nonsense substitutions, and branches whose parent contains an internal stop codon. We also dropped every branch with more than 10 substitutions, where the parent is a poor stand-in for the background each substitution arose on. Dropping substitutions on long branches removes 80% and 50% of potential training substitutions from S9 and rbcL respectively. Synonymous substitutions were kept as targets, since they inform the mutation spectrum and the balance between synonymous and nonsynonymous change. The S9 training set has 127,671 synonymous and 31,949 nonsynonymous substitutions, the rbcL training set has 96,137 synonymous and 59,036 nonsynonymous substitutions, and the spike training set has 60,302 synonymous and 93,966 nonsynonymous substitutions.

### Held-out clades

We evaluated models on held-out clades, whole subtrees whose branches and sequences were kept out of training. To demarcate each clade, we walked from a randomly chosen tip back toward the root until the branches traversed at least five nucleotide substitutions, and held out the node reached together with all of its descendants. Clades containing more than 1% of a tree’s tips were skipped, and seed tips were drawn until 10% of tips were held out. Each branch takes the label of its child, so the stem branch leading into a held-out clade is held out with it. We split each of the five S9 trees, the rbcL tree and the spike tree separately, which gave 778 held-out S9 clades, 273 rbcL clades and 81 spike clades. After applying the long branch threshold described above, these clades hold 13,975 S9 substitutions, 10,833 rbcL substitutions and 34,710 spike substitutions.

Held-out nodes, both tips and reconstructed ancestors, were excluded from the masked language modeling corpus as well as from the training substitutions. The trees and ancestral sequences themselves were inferred once from all sequences, before the split. We did not set aside a separate validation set. In the S9 training sweep, held-out clades were used to choose *λ*, the masked language modeling corpus and the training length. The rbcL and spike models used the S9 recipe unchanged, so their held-out clades were not used to choose any setting.

### Model architecture

Pinion’s protein language model is fine-tuned from ESMC 600M [28], a 36-layer transformer of width 1152. Both objectives read ESMC’s own output head: masked language modeling at masked positions, and the log-odds *ℓ* at every position of the unmasked parent, so the two objectives share every parameter of the language model. The model receives only the parent sequence, with no label for phylum, clade or position in the tree. The scale parameter *κ* is a single positive scalar per protein with learned *κ* = 0.83 for S9, *κ* = 0.89 for rbcL and *κ* = 0.92 for spike.

The mutation spectrum comes from a separate mutation head that reads the parent’s nucleotide coding sequence, since the language model sees only amino acids and cannot distinguish synonymous codons. The head is a two-layer transformer (width 128, four attention heads, learned positional embeddings) whose output is averaged over positions and projected to 12 logits, one for each type of nucleotide change. Each candidate’s mutation rate *µ*(*m*) is the exponentiated logit for its type of change. The spectrum can therefore differ between parents, but not between positions within a parent. The mutation head adds 0.6 million parameters to ESMC.

### Model training

We trained each model in a single stage from the pretrained ESMC weights, minimizing *L* = (1 *− λ*) *L*_MLM_ + *λ L*_subst_. Each step drew a batch of 16 substitution records and a separate batch of 16 sequences for masked language modeling. The masked language modeling corpus contains the amino acid sequences of all training nodes, tips and reconstructed ancestors, with duplicates removed. In each sequence we masked 15% of residues, chosen independently, and replaced every masked residue with the mask token.

We used AdamW with a learning rate of 10*^−^*^4^ for the ESMC parameters and 2 *×* 10*^−^*^3^ for *κ* and the mutation head, weight decay of 0.05 on all parameters, 100 warmup steps followed by cosine decay to zero and gradients clipped at norm 1. Training used bf16 mixed precision and no dropout. Each model trained for 10,000 steps, which is 1.0 epoch of the S9 substitution records, 1.03 epochs of the rbcL records and 1.04 epochs of the spike records, and we used the final checkpoint of a single run. A run took about 1 hr for S9 and 2 hr for rbcL on one H100 80 GB GPU.

### Context-free baseline

As a baseline without epistasis, we fit a classical site-wise mutation-selection model [21,23, 25]. Each alignment column *i* has one amino acid fitness profile *β_i_*(*v*), shared across the whole tree, so a mutation *m* from *r* to *v* at column *i* has *γ*(*m*) = *β_i_*(*v*)*−β_i_*(*r*) in any genetic background. Because *β* is fit directly in units of *γ*, the baseline needs no *κ*. Candidates are weighted by *µ*(*m*) *ϕ*(*γ*(*m*)) and normalized as in Pinion, with *µ* taken from Pinion’s trained mutation head and held fixed. The two models therefore share the mutation spectrum and the fixation law, and differ only in whether selection depends on the sequence background. The profiles, centered within each column, minimize *L*_subst_ on the training substitutions plus an L2 penalty, and were fit by L-BFGS. We chose the L2 penalty of 0.01 based on the likelihood of about 15% of training substitutions held out by taxonomic group, and then refit on all training substitutions. rbcL and spike each have one set of profiles and S9 has one per phylum, since each S9 phylum has its own alignment. This baseline supplies the context-free row of Table 1 and the context-free comparisons in the Rubisco results.

### Related modeling approaches

Pinion builds on recent models that learn protein evolution from phylogenetic data (Table 2). DASM [16] combines a neutral nucleotide mutation model with learned amino acid selection factors to predict a child antibody sequence, given its parent and a fitted branch length. A DASM-style model trained with the whichmut objective of the netam implementation of DASM [19] instead normalizes mutation-selection weights over the parent’s single-nucleotide neighbors, as Pinion does. Haddox et al [20] uses this objective to extend DASM to SARS-CoV-2 evolution. antiGen [18], trained on viral phylogenies, normalizes scores jointly over positions and amino acid replacements, without an explicit mutation model. PEINT [60] predicts a related protein sequence conditional on an input sequence and evolutionary distance, using pairs of observed sequences from phylogenetic trees. MutaGAN [61] likewise generates descendant sequences, using a sequence-to-sequence generative adversarial network trained on parent-child pairs from an influenza hemagglutinin phylogeny.

The mutation-selection factorization shared by Pinion and DASM follows classical codon models [21,23]. DASM extends DNSM [62], which learns one selection factor per site, to one selection factor per site and amino acid. Related work in antibodies combines nucleotide mutation models with selection scores derived from protein language models [63].

DASM uses Thrifty [64] to estimate mutation probabilities from out-of-frame antibody sequences and holds this mutation model fixed during selection training. We instead learn a parent-specific spectrum of relative nucleotide mutation rates jointly with selection. Synonymous changes have *γ*(*m*) = 0 and *ϕ*(0) = 1, so their weights depend on the mutation spectrum alone and give the joint fit a neutral reference.

### Evaluation metrics

Information gain and top-10% recall are defined in the Model section, and we report both over held-out substitutions, with information gain averaged across them. The uniform null over the *C* = 9*n* candidates includes nonsense candidates. Nonsynonymous information gain averages over nonsynonymous substitutions only, so that it gives no credit for predicting synonymous changes, and nonsynonymous recall likewise ranks within the parent’s nonsynonymous candidates. Tied candidates, such as a parent’s synonymous candidates of one mutation type, share their average rank. Intervals are 95% percentile intervals from 2000 bootstrap draws of held-out clades, where each draw resamples whole clades with replacement and keeps all of their substitutions. These intervals reflect which clades were held out, not variation between training runs.

To compare with models that operate only in amino acids (Table 1), we also scored held-out nonsynonymous substitutions over the 19*n* single amino acid changes of the parent protein, against a uniform null of 1*/*(19*n*). For Pinion, its codon-level ablations and the context-free model, the probability of an amino acid change is the sum of *P* over the nonsynonymous candidates that produce it, renormalized over the nonsynonymous pool, so a change that no single-nucleotide mutation reaches receives zero probability. antiGen and the amino-acid-space ablation of Pinion score the 19*n* changes directly. Recall in this space ranks the observed change among all 19*n*.

### Distribution of fitness effects

For Figure 4 and Figure 6, we estimated *γ* = *κℓ* for every nonsynonymous candidate of every unique parent sequence in the corpus, from a single forward pass over the unmasked parent. The distribution of available mutations pools these candidates, counting each once per parent and without weighting by the mutation spectrum *µ*, and is summarized by a random sample of 200,000. The distribution of realized substitutions takes each observed nonsynonymous substitution’s *γ* under its parent, and pools training and held-out substitutions, about 93% of which are training substitutions for both proteins. For S9 we also compared the two distributions as a fixation propensity, the ratio of the realized density to the available density in bins of width 0.25.

### Drift-selection balance in S9

For Figure 5, we analyzed the Actinomycetota tree, computing *γ* for all 19 alternative amino acids at every site of every node from one forward pass over the node’s own sequence. We restricted the analysis to the 128 alignment columns occupied in at least 99% of nodes and to the 22,696 nodes that carry a residue at 95% or more of these sites. At each site, a node’s deficit is the largest *γ* among the 20 amino acids, which is zero when the node already carries the best one, and the site is off peak when its deficit is positive. A node’s peak is the genotype with the best amino acid at every site, which treats its landscape as additive, and its altitude is the sum of its deficits, in units of *γ* below the peak. For the drift-selection expectation [22], Kimura fixation probability gives *ϕ*(*γ*)*/ϕ*(*−γ*) = *e^γ^*, so that at stationarity on a fixed landscape each site carries amino acid *v* with probability proportional to *π*(*v*) *e^γ^*^(^*^v^*^)^. We took *π* as the neutral amino acid frequencies of a codon model at the GC content of S9 sequences, and summed over sites on each tip’s own fitness profile to give its expected altitude, the variance of that altitude and its expected number of sites off peak.

An amino acid change is demarcated as ‘allowed’ when its *γ* exceeds *−*1, counting all 19 alternative amino acids at a site whether or not a single nucleotide change reaches them. A median of 24 of a tip’s 52 allowed changes are one nucleotide change away. We took as fixations the 3129 branches between eligible nodes that change exactly one amino acid, with no change in gaps. At each site that a fixation leaves unchanged, a change closes when it is allowed in the parent but not in the child, and opens in the reverse case, and we compared the numbers closed and opened per fixation with a geometric distribution at their pooled mean. For 3D distance we used the minimum heavy-atom distance between residues of S9 in the *M. smegmatis* 70S ribosome structure (PDB 8FR8 ) [65], mapped onto alignment columns through the strain MC2 155 sequence. We compared closings and openings by distance from the fixed site with the same counts by distance from a randomly chosen other site. For coupling, a site’s shift is the root-mean-square change in *γ* over its 19 alternatives, and we averaged the shift that fixations at site *j* cause at site *i*, over sites with at least 3 fixations and pairs with at least 3 fixations. We symmetrized this matrix and applied the average product correction used in contact prediction [66], then measured precision against contacts within 5 Å over pairs at least six residues apart in sequence.

### dN/dS in Rubisco

For Figure 6D and Figure 7 we examine dN/dS across the rbcL tree. Because synonymous candidates have *γ*(*m*) = 0 and *ϕ*(0) = 1, the model implies a dN/dS for each parent, *ω*(*x*), which we tested against substitutions on the rbcL tree. These comparisons use every branch of the tree, including those above the 10-substitution cap, with *γ* computed from each unmasked parent and *µ* from the mutation head. A branch’s synonymous changes set the expectation for its number of nonsynonymous changes. With *k*_syn_ synonymous changes off parent *x*, the expected number of nonsynonymous changes, were they neutral, is *k*_syn_ times the ratio of nonsynonymous to synonymous mutation supply at *x*, each the sum of *µ*(*m*) over the mutations of that kind available from *x*. Empirical dN/dS is the observed number of nonsynonymous changes divided by this neutral expectation, each summed over branches. Weighting each nonsynonymous *µ*(*m*) by *ϕ*(*γ*(*m*)) gives the model’s expectation instead, so the model’s dN/dS over a set of branches is the average of *ω*(*x*) at their parents, weighted by each branch’s neutral expectation.

For each unit-wide class of *γ*, we restricted both the observed changes and the neutral expectation to nonsynonymous candidates in that class, and compared the resulting dN/dS with the unscaled *ϕ*(*γ*), over all branches and over held-out branches. To compare across the tree, we cut it from the tips toward the root into 886 disjoint tiles of adjacent branches, each holding at least 200 synonymous changes, and compared empirical with model dN/dS across tiles by Spearman correlation. For each major clade, we pooled dN/dS over its branches, compared observed with model-expected changes at *γ >* 1, and summarized the *γ* of its realized nonsynonymous substitutions, as defined above, by their median and the share above 1. We repeated each comparison with the context-free baseline, and 95% intervals come from resampling plant families.

### Context dependence in Rubisco

These analyses use *γ* for every amino acid at each of the 475 alignment columns present in at least 99% of nodes, computed for every node of the rbcL tree from one forward pass over its sequence. For Figure 8, we measured how a substitution changes fitness effects elsewhere. We took branches that change exactly one amino acid and computed the shift Δ*γ* = *γ*_child_ *− γ*_parent_ for each alternative amino acid at every site that kept its residue, summarizing each site by the root-mean-square shift over its 19 alternatives. Under an additive landscape, every such shift would be zero. We kept the 13,666 of 21,110 such branches that are confidently reconstructed, where at least 80% of descendant tips carry the derived residue, at least 80% of sister tips carry the ancestral one and branch support is at least 0.8. Distance is the minimum heavy-atom distance between residues in activated spinach Rubisco (PDB 8RUC ) [67], taken over all pairs of large subunits so that contacts across subunit interfaces count. The distance analyses use the 13,269 of these branches whose substituted site is resolved in the structure. For each branch we computed the share of its total squared shift at sites within 5 Å of the substituted site, and at such contacts more than three positions away in sequence, and compared both with a null that measures each branch’s shifts from another branch’s substituted site.

To compare fitness profiles across the tree in Figure 9, we represented each node by its within-site-centered profile *γ̃_i,v_* = *κ* (*ℓ_i,v_* − *ℓ̅_i_*), the effect of each amino acid at site *i* relative to the site’s mean over all 20. We fit a principal component analysis, without scaling the features, to up to 400 nodes from each major clade so that no clade dominates the components, and projected every node onto it. The variation explained by clade is the between-clade share of variance in the first two components. Figure 9A shows up to 600 nodes from each combination of major clade and photosynthetic pathway (6411 of 88,332 nodes). To draw the tree through them, we added the common ancestors of the sampled nodes and joined each node to its nearest retained ancestor, so branching order is exact and runs of unsampled nodes along a lineage are drawn as one segment.

We identified C3*→*C4 origins as C4 nodes whose parent is C3 or C3-C4, with pathway confidence of at least 0.9 at both and at least two C4 tips, which gave 36 origins in 10 families, assigning each origin the majority family of its C4 tips. An origin’s profile shift is the mean profile of its internal C4 descendants minus that of its parent. Its convergence is the cosine between this shift and the mean shift of origins in other families, with each family weighted equally, so that history shared within a family cannot count as convergence. We repeated this at sites where descendants still carry the ancestral residue. Placebos are pure-C3 internal branches matched to each origin by taxonomy, size and depth, and intervals come from a hierarchical bootstrap over families and then origins.

### Reproducible research

#### Data

Code for lattice protein generation is available at github.com/holotypebio/trellis and synthetic phylogenies viewable at nextstrain.org/groups/holotypebio?filter=trellis-v2. Code for data ingest and phylogenetics of S9 is available at github.com/holotypebio/s9 and resulting phylogenies viewable at nextstrain.org/groups/holotypebio?filter=PF00380.20. Code for data ingest and phylogenetics of Rubisco is available at github.com/holotypebio/rubisco and the resulting phylogeny viewable at nextstrain.org/groups/holotypebio/rubisco-nt-full/rbcL.

#### Analysis

All data, analysis workflows and figure generation code are available in the GitHub repo github.com/holotypebio/pinion. Model training is orchestrated with the public repo github.com/holotypebio/manifold. Training and evaluation corpora and model checkpoints are available from s3://holotypebio-pinion as detailed in the Pinion repo.

## Acknowledgements

We thank Garyk Brixi, Brian Hie, Erick Matsen and Ivan Specht for feedback on this work. This research was supported by Starfish Neuroscience, Triggerfish Inc and Maracot Inc.

## Author Contributions

Trevor Bedford: synthetic lattice protein data generation, model architecture, analysis of lattice proteins, S9 and Rubisco, primary manuscript writing. Rayan Chikhi: empirical data ingest and bioinformatics for S9 and Rubisco, manuscript methods. Zehui Li: model implementation and trainer. Sanjay Srivatsan: broader contextual guidance.

## Supporting Information

The Supporting Information has Figures S1–S11 and these sections:

- Supporting Results
- Supporting Methods

## Supporting Information

### Supporting Results

#### Lattice protein corpus and data splits

We use lattice proteins [26] to test whether models can recover fitness effects and predict evolutionary substitutions in a system with known fitness landscapes and evolutionary histories. Each protein consists of 18 amino acids encoded by a 54-nucleotide DNA sequence and folds as a self-avoiding walk on a two-dimensional square lattice (Figure S1). Non-bonded residues at adjacent lattice positions interact through amino-acid-specific contact energies [68]. These energies determine the Boltzmann distribution over conformations, with the lowest-energy conformation defining the native fold. We define fitness as the frequency of the protein in its native fold multiplied by the negative binding energy of that fold to the ligand [27]. High fitness thus requires both stable folding and favorable binding.

We evolve these proteins at the DNA level under origin-fixation dynamics, where mutations arise rarely enough that each fixes or is lost before the next appears [9]. At each step, we evaluate the fitness effects of all single-nucleotide mutations and sample the next substitution in proportion to its mutation rate and Kimura fixation probability [8], which depends on its fitness effect and the effective population size. Synonymous mutations are neutral and mutations introducing stop codons are lethal. We generate distinct fitness landscapes for 1000 ligands, divided equally between simple four-residue ligands and more complex bent shapes. We vary mutation spectra and effective population sizes among ligands and generate both independent evolutionary trajectories and branching phylogenies on each landscape.

We evaluate models by predicting the next substitution, scoring information gain relative to a uniform baseline and top-10% recall as the fraction of realized substitutions in the model’s top 10% of candidates. Because lattice protein fitness is exactly computable, we also measure the Spearman correlation between the model’s fitness ranking and the true fitness ranking of nonsynonymous mutations. We evaluate each metric on the training sequences themselves, unseen clades from the training trees, independent trajectories on training landscapes and entirely new ligands, a progression of increasing distribution shift (Figure S2).

**Figure S1.**
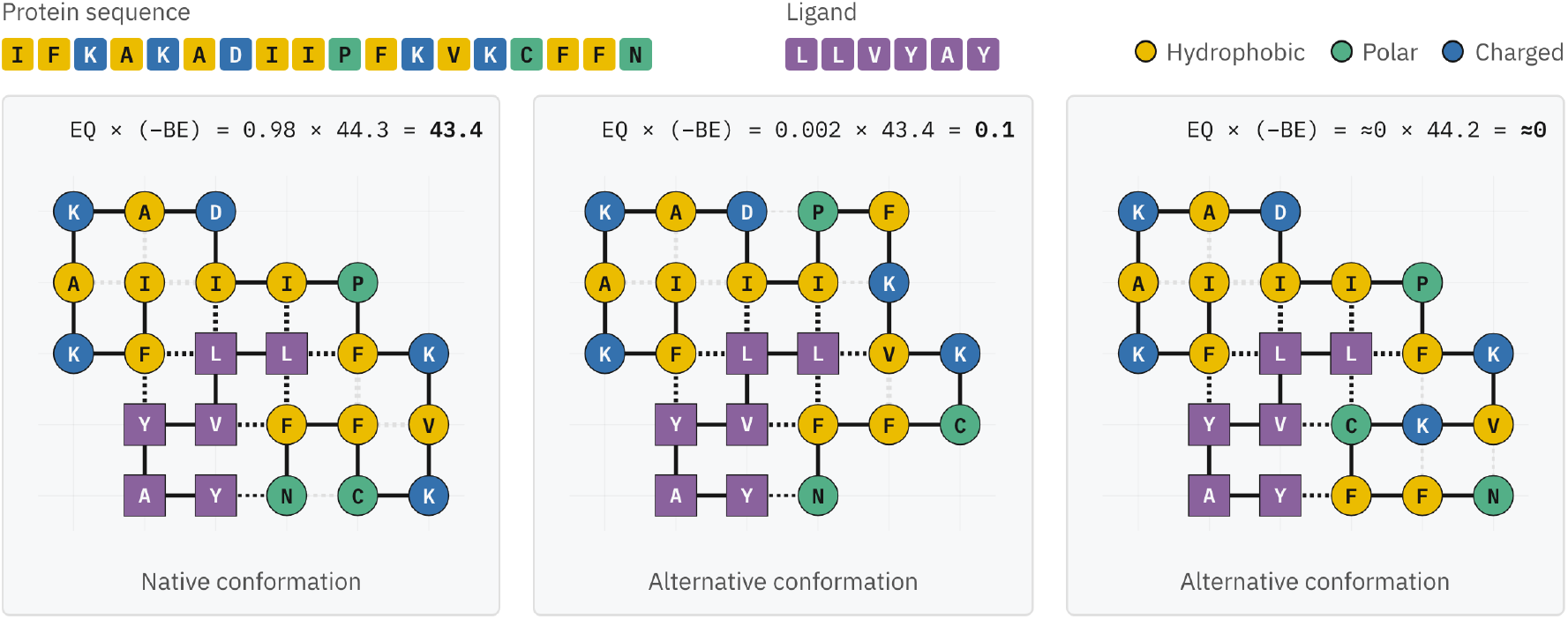
Lattice proteins as a synthetic system with a known fitness landscape. Each sequence folds as a self-avoiding walk on a two-dimensional square lattice. Residues are colored by class (hydrophobic, polar, charged) and interact through contacts between lattice-adjacent, non-bonded positions. Panels show representative conformations drawn from the Boltzmann ensemble at temperature *T* , with the target ligand (purple) held fixed. Fitness combines fold stability and ligand binding as *f* = EQ *×* (*−*BE), where EQ is the equilibrium fraction of the ensemble in the native (lowest-energy) fold and *−*BE is the negative binding energy of that native fold to the ligand.

**Figure S2.**
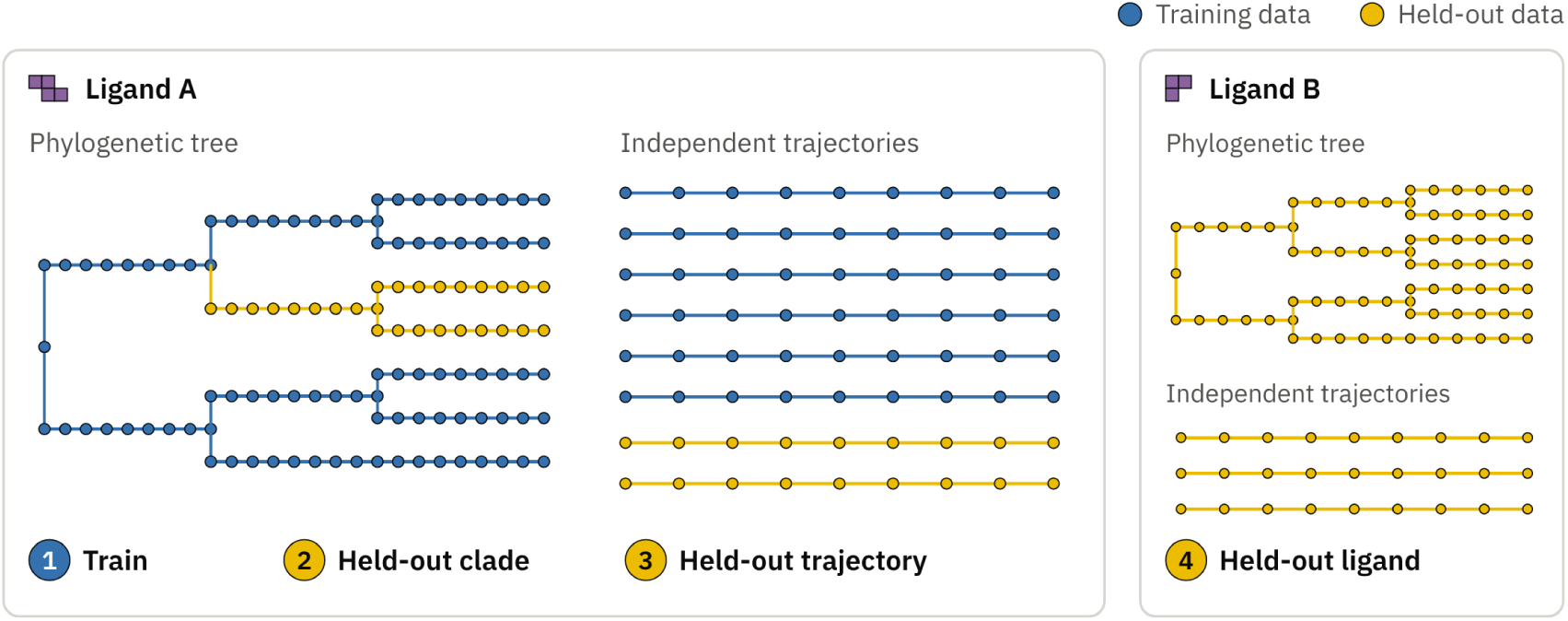
Lattice protein evaluation uses increasing levels of held-out data. Within a training landscape (defined by one ligand), *train* is the parent sequences and substitutions the model saw, *held-out clade* is unseen branches of the same phylogenetic tree, *held-out trajectory* is independent evolutionary walks on the same landscape, and *held-out ligand* uses branches and trajectories for an entirely new landscape.

### Sequence frequencies at equilibrium

Protein language models are commonly trained by masked language modeling (MLM), predicting masked amino acid residues from the surrounding sequence [13]. Models trained with this objective predict mutational effects measured by deep mutational scanning, with Spearman rank correlations of approximately 0.4 in the ProteinGym benchmark [14]. Here, we describe the population genetic basis for this objective, which holds for sequences sampled at equilibrium on a fixed fitness landscape, and test it on synthetic lattice proteins.

We consider a haploid population evolving on a constant fitness landscape in the weak mutation regime, where substitutions occur one at a time. The success of each mutation depends on its selective effect *s* scaled by effective population size *N_e_* to yield *γ* = 2*N_e_s*. This gives the Kimura fixation probability relative to the neutral rate [8],

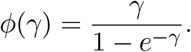

To isolate selection, we assume a reversible mutation process with a uniform reference distribution over amino acid sequences.

At stationarity, the probability of finding the population fixed for sequence *a* at a randomly sampled time is

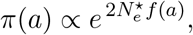

where *f* (*a*) is its fitness, *N_e_* is the haploid effective population size and 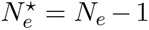 under the haploid Kimura convention used here [22]. For large populations, 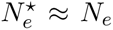 and we write *N_e_* in the following. This is a statistical energy function with inverse temperature 2*N_e_*, where large populations concentrate on fitness peaks and small populations are more dispersed by drift.

At a site *i*, we compare variant *v* and reference *r* with fitness difference *s* = *f_v_ − f_r_* while holding the remaining sequence a_\i_ fixed (Figure S3). Detailed balance of the fixation chain, with *ϕ*(*γ*)*/ϕ*(*−γ*) = *e^γ^*, gives the equilibrium log-odds

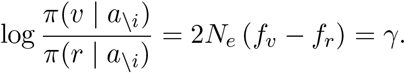

Thus equilibrium log-odds measures the scaled selection coefficient [21]. Because the comparison holds the rest of the sequence fixed, it includes the effects of epistasis.

### Masked language modeling

The stationary relationship described above motivates masked language modeling as a training objective [13]. We mask residue positions *M* in a protein sequence *a* and train a model with parameters *θ* to reconstruct them from a corrupted input *ã*. The masked cross-entropy loss is

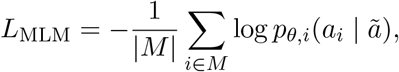

averaged over sequences and choices of *M* . With the residue at site *i* masked, the model gives the probability *p_θ,i_*(*v | a*_\i_) of each amino acid *v* at that site given the rest of the sequence (Figure S4). Because evolved sequences are draws from *π*, this estimates *π*(*v | a*_\i_) and the masked log-odds

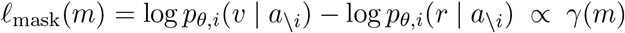

is proportional to the scaled selection coefficient of the residue change that *m* induces. The standard MLM / pLM log-odds *is* a selection coefficient. A perfectly calibrated model would give *ℓ*_mask_ = *γ* exactly. In practice, neural classifiers are often miscalibrated [69], so *ℓ*_mask_ tracks *γ* only up to an unknown overall scale.

**Figure S3.**
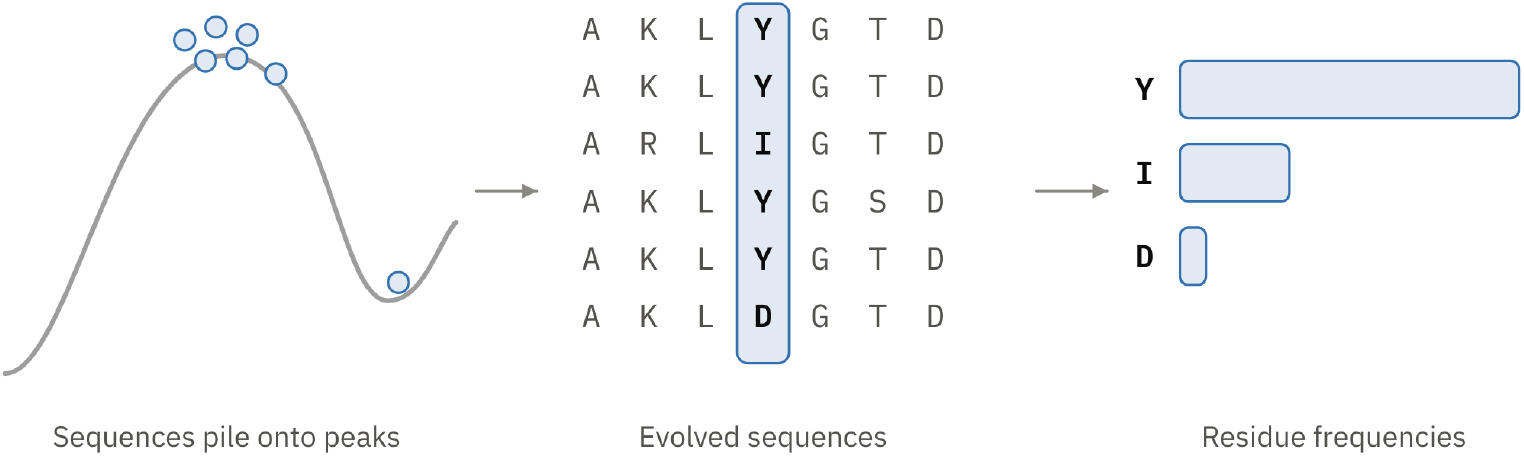
Equilibrium residue frequencies encode fitness differences. For a fixed sequence context, log-frequency odds gives the scaled selection coefficient.

**Figure S4.**
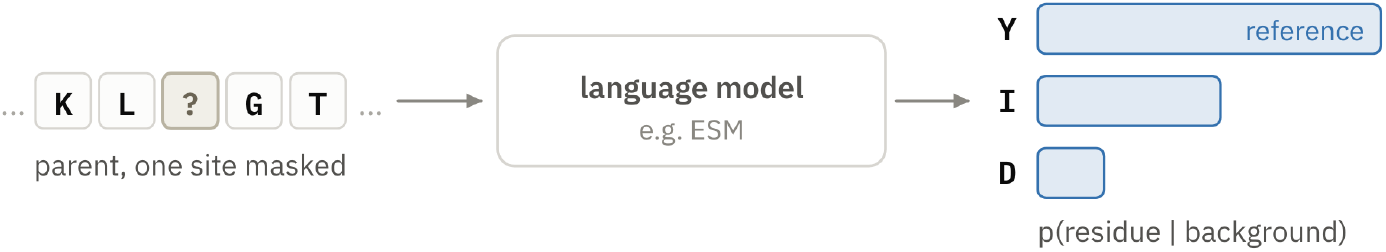
A masked model reconstructs a masked residue from its context, estimating the site-conditional frequency *p*(residue *|* context). Its log-odds against the reference residue is *ℓ*_mask_.

Masked log-odds require a separate forward pass for each site. We score every candidate from a single forward pass over the unmasked sequence, using the wildtype-marginal log-odds of the main text,

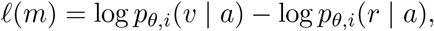

which performs nearly as well on deep mutational scanning [13]. We use this readout for every model here, including pure masked language modeling.

### Converting log-odds to substitution probability

We convert model log-odds into fixation probabilities and normalize across candidate mutations (Figure S5). We introduce a single positive scalar *κ* to calibrate the overall scale of these estimates *γ*(*m*) = *κℓ*(*m*). Each candidate is then weighted by its fixation probability and these weights are normalized over the potential mutations,

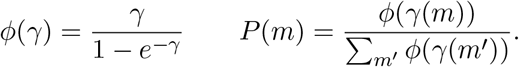

Beneficial mutations receive weights greater than 1, deleterious mutations receive weights less than 1, and synonymous changes have *γ*(*m*) = 0 and *ϕ*(0) = 1. Under weak selection (*|s| ≪* 1), *N_e_* and *s* enter only through their product 2*N_e_s*, so *κ* calibrates the model’s estimate of this combined quantity.

**Figure S5.**
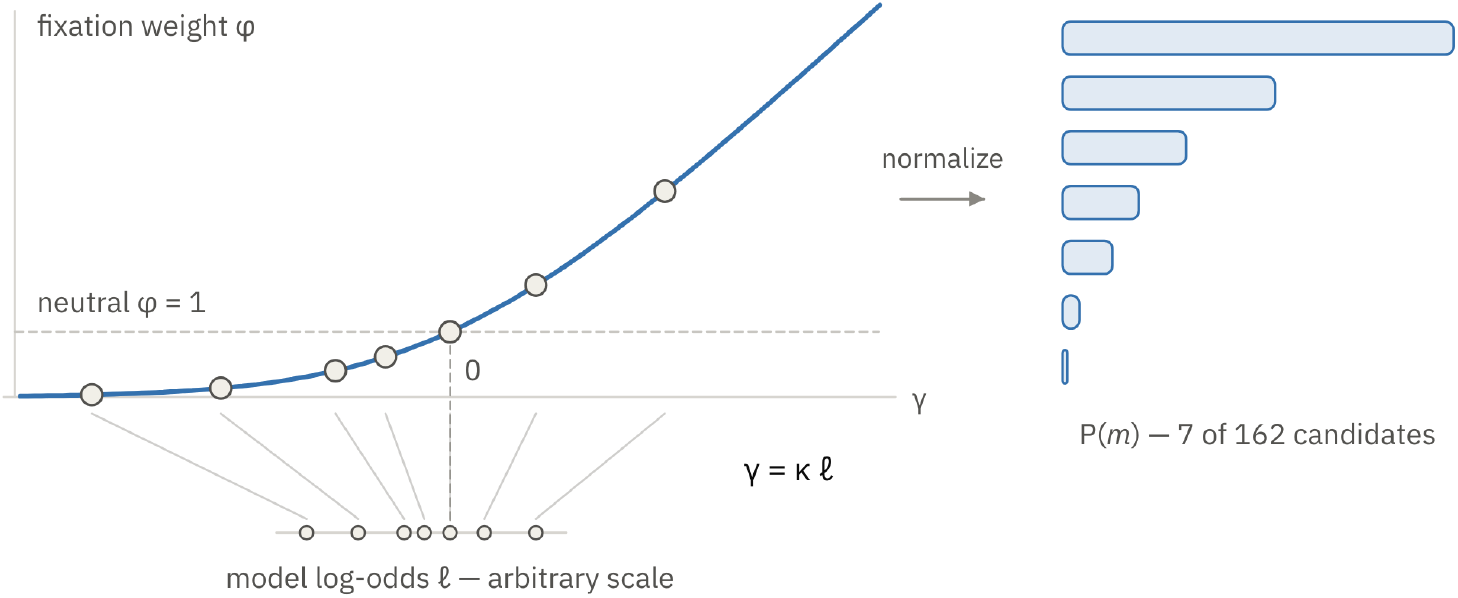
The readout maps the language model’s log-odds *ℓ* with arbitrary scale to *γ* = *κℓ*, applies the Kimura tilt *ϕ*(*γ*) and normalizes to a distribution over candidate substitutions.

When the training corpus represents the stationary distribution on a fixed landscape, the masked conditionals provide estimates of scaled selection. To test this approach on lattice proteins, we train a small transformer with 4.9 million parameters from scratch by masked language modeling alone (see Supporting Methods). This objective never sees *κ*, so after training we fit it as the single value that maximizes the probability *P* (*m*) assigns to the training substitutions.

### Thinning the training corpus

Closely related sequences share inherited residue patterns, and densely sampled lineages give these patterns greater weight in the training loss. To reduce redundancy, protein language model training commonly clusters sequences by protein identity and samples representatives from the clusters [13]. Without thinning, phylogenetic happenstance in covariance across sites can masquerade as epistatic relationships. We find that this thinning improves generalization of fitness prediction in the lattice system when training solely with the MLM objective (Figure S6). Notably, performance for held-out clades declines with thinning, while performance for held-out trajectories improves with modest thinning. We select thinning at 94% identity for our MLM model, the threshold with the highest nonsynonymous Spearman correlation on held-out trajectories.

**Figure S6.**
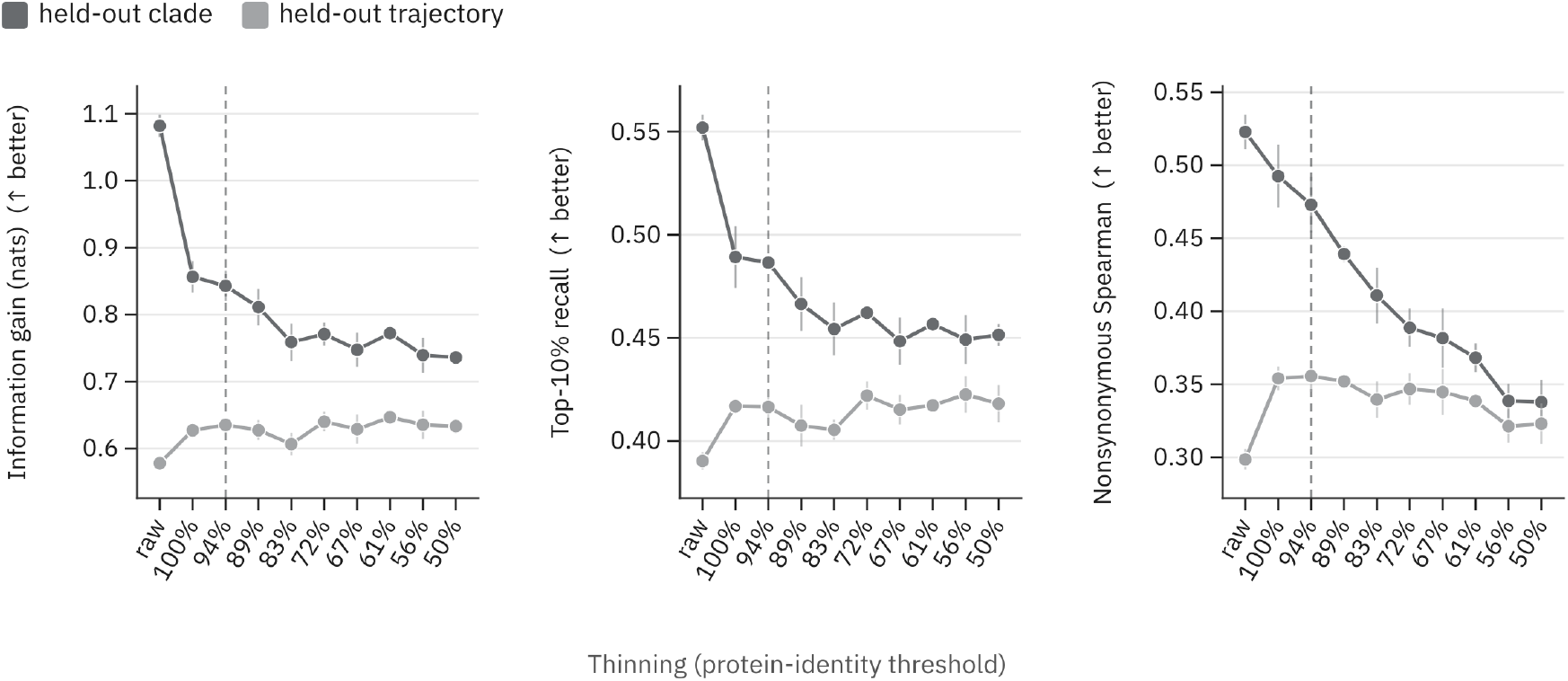
Thinning the training corpus improves generalization of fitness prediction from masked language modeling. Performance of models trained solely by masked language modeling as a function of the protein-identity threshold used to thin the training corpus. The x-axis ranges from the unthinned corpus to representatives clustered at 50% identity. Panels show information gain over a uniform baseline, top-10% recall and Spearman correlation between model log-odds and true selective effects. Points show means over training seeds, with error bars giving *±*1 s.d. Results are for simple and complex ligands combined, with information gain and top-10% recall scored on nonsynonymous substitutions.

### Next-substitution prediction

Thinning reduces redundancy, but does not ensure that the remaining sequences represent equilibrium. Lineages sampled during adaptation or following a change in environment need not have reached their stationary distribution. We instead train the model to predict the observed transitions between sequences (Figure S7). In the lattice trajectories and trees, each training transition consists of a parent DNA sequence *x* and the single-nucleotide substitution *m^∗^* producing its child. The entire parent protein *a* remains visible, and a single unmasked forward pass supplies the wildtype-marginal log-odds *ℓ* for every candidate amino acid change. Under this objective, *ℓ* is trained directly against observed substitutions rather than standing in for masked log-odds. We gather the scores for the single-nucleotide neighbors of *x*, apply the same fixation weights and normalize jointly over candidate positions and replacements.

The substitution cross-entropy loss is

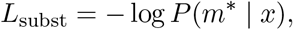

averaged over observed transitions. Synonymous events remain in the loss, with their selective effects fixed at zero. Gradients pass through the fixation weights and their normalization into the protein language model and the global calibration parameter *κ*. This objective fits the conditional probability of a substitution given its parent, so it does not require parent sequences to be sampled at equilibrium. The supervision comes from observed sequence changes, without requiring fitness measurements as training labels.

**Figure S7.**
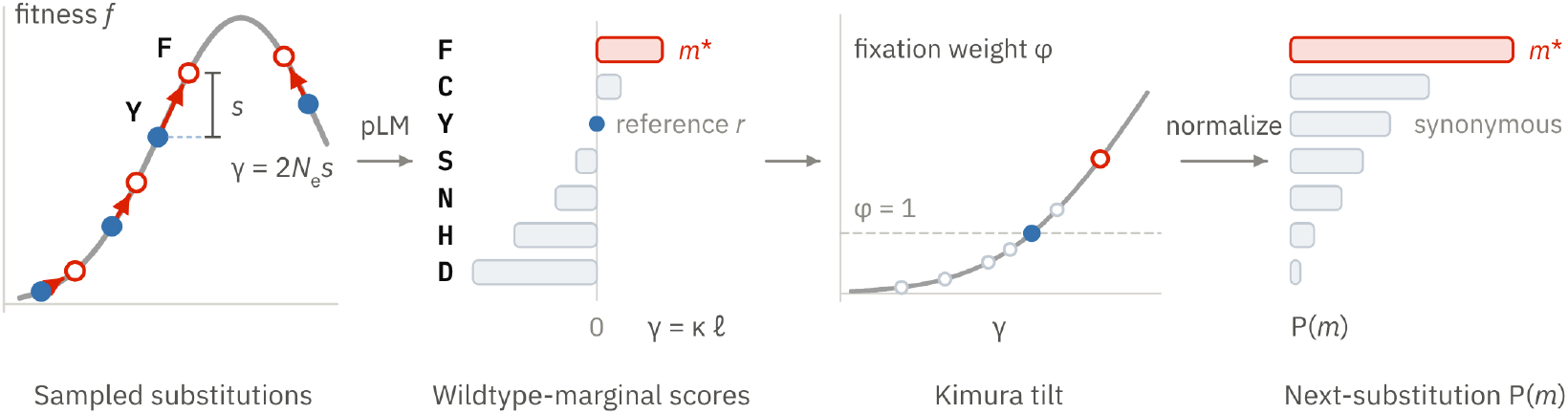
Learning scaled selection coefficients from realized substitutions. Wildtype-marginal scores of potential single-nucleotide mutations produce estimates of scaled selection coefficient *γ* = *κℓ*. These *γ* estimates are then converted into fixation probabilities and normalized to score realized substitutions.

Nucleotide mutation rates are unequal and can vary across sequence backgrounds. DASM [16] accounts for mutation bias using a fixed nucleotide mutation model fitted to out-of-frame antibody sequences, alongside a learned amino acid selection model. Similarly, we use a separate nucleotide encoder with parameters *ψ* to predict a parent-specific spectrum of relative rates for the 12 directed nucleotide changes. These mutation weights multiply the fixation weights, so that the probability of the next substitution is proportional to *µ_ψ_*(*m | x*) *· ϕ*(*γ*(*m*)). We train both components jointly, using synonymous changes to anchor the mutation spectrum and nonsynonymous changes to learn selective effects through the protein model.

### Co-training masked language and next-substitution objectives

We next test whether combining residue reconstruction and substitution prediction improves performance. Both objectives train the same protein model, with their relative weights controlled by *λ* so that

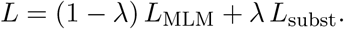

Here, *λ* = 0 gives pure masked language modeling and *λ* = 1 gives pure substitution training.

With the MLM corpus thinned at 94%, we find clear evidence that training on substitution signal improves task performance over pure masked language modeling for both held-out clades and held-out trajectories (Figure S8). However, we find that intermediate *λ* weights give higher information gain, higher top-10% recall and higher Spearman correlation than pure substitution training as well. Information gain plateaus between *λ* = 0.4 and 0.6, while Spearman correlation peaks at *λ* = 0.4 and declines as the substitution weight increases further. We use *λ* = 0.4 in subsequent experiments to balance information gain against Spearman correlation.

We then repeat the thinning experiment under co-training at *λ* = 0.4 (Figure S9). Here we thin the sequences used for MLM while retaining the full set of substitution training examples. Performance is less sensitive to thinning than under pure MLM, and co-training on the unthinned corpus outperforms the best-thinned MLM on the held-out evaluations. For held-out clades, nonsynonymous information gain is 1.88 under co-training on the unthinned corpus, compared with 1.18 for the best MLM. Similarly for held-out trajectories, nonsynonymous information gain is 1.11 under co-training and 0.72 under MLM.

**Figure S8.**
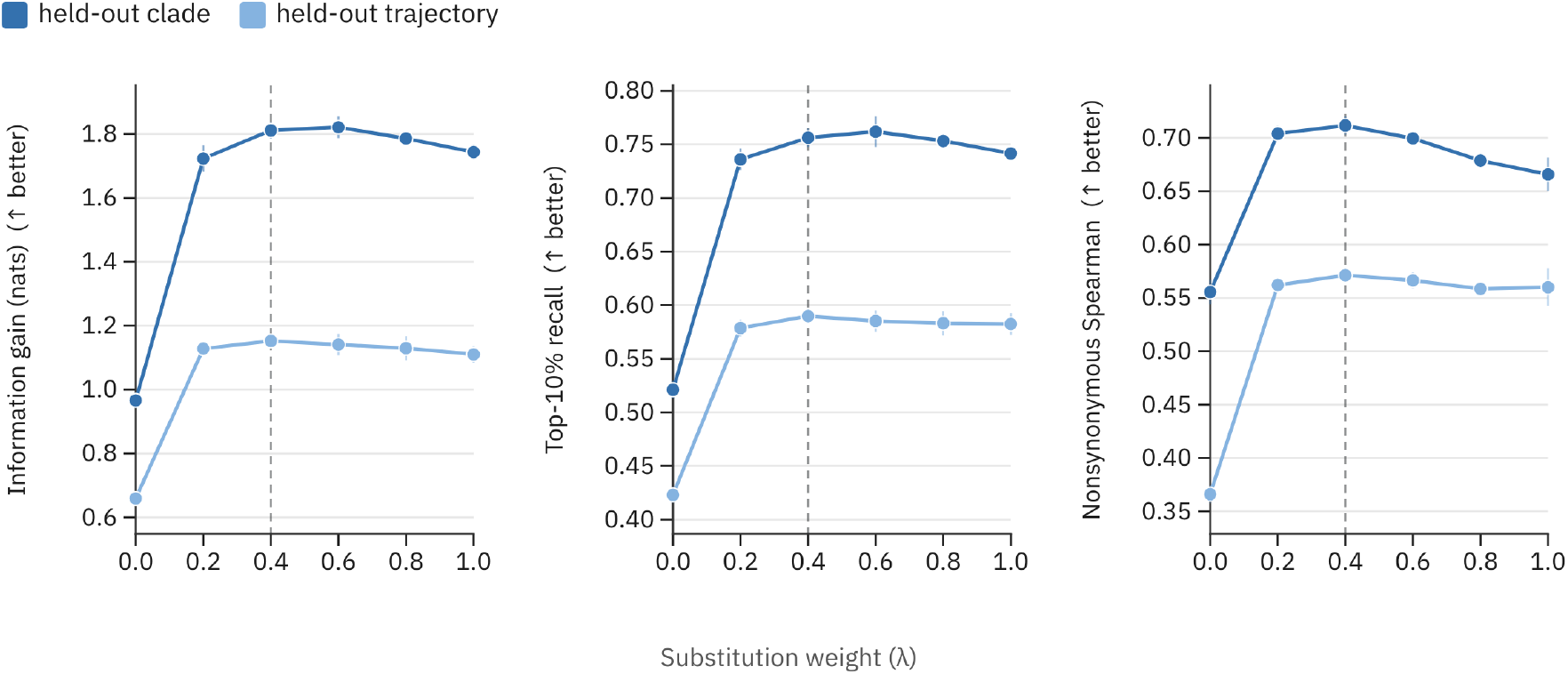
Co-training improves next-substitution prediction. Performance as a function of the substitution weight *λ* in the combined objective *L* = (1 *− λ*) *L*_MLM_ + *λ L*_subst_, where *λ* = 0 is pure masked language modeling and *λ* = 1 is pure substitution training. The training corpus is thinned at 94%. Panels show information gain over a uniform baseline, top-10% recall and nonsynonymous fitness Spearman. Points show means over training seeds, with error bars giving *±*1 s.d. Results are for simple and complex ligands combined, with information gain and top-10% recall scored on nonsynonymous substitutions.

### Scaling with data and model size

We repeat model training and evaluation on nested subsets of 50 to 950 training ligands and with smaller (0.85M) and larger (26M parameter) transformer models (Figure S10). The 4.9M parameter model is largely sufficient for the full 17.1M substitution / 950 ligand corpus. At 950 ligands, the 26M model adds 0.06 nats of nonsynonymous information gain on held-out trajectories and ligands, while the 0.85M model falls 0.11–0.13 nats short. Performance scales log-linearly with corpus size, with each doubling of training ligands adding 0.11–0.16 nats of nonsynonymous information gain on held-out trajectories and ligands, more for larger models. The 26M model shows no sign of saturating by 950 ligands, while the 0.85M and 4.9M models begin to level off over the last doubling. Held-out clades are the exception, rewarding capacity to retain each training landscape in detail. With a fixed number of training steps, the 0.85M model loses ground beyond 200 ligands and the 4.9M model peaks at 476 ligands, while the 26M model continues to improve.

### Modeling adaptive trajectories

The lattice protein simulations start from a random initial sequence and then climb towards a high fitness conformation over the course of 100 steps, with most of the climb completed within the first 30 to 50 steps (Figure S11). We compare selective effects, dN/dS and the ranking of mutations between an oracle that knows the true landscape and the trained model. Initial substitutions are strongly beneficial and level off to slightly beneficial with median *γ* of 1.3 by step 70. Expected dN/dS starts well above 1, falls below 1 at step 24 as evolution shifts from adaptation to purifying selection, and declines below 0.1 by step 70. The model shows the same dynamics, placing the dN/dS crossing at step 16, but its early estimates of *γ* and dN/dS are attenuated toward neutrality. Early in the climb the model lacks information about the target ligand and this only emerges organically as evolution refines the sequence towards its target as demonstrated by the rising Spearman correlation.

**Figure S9.**
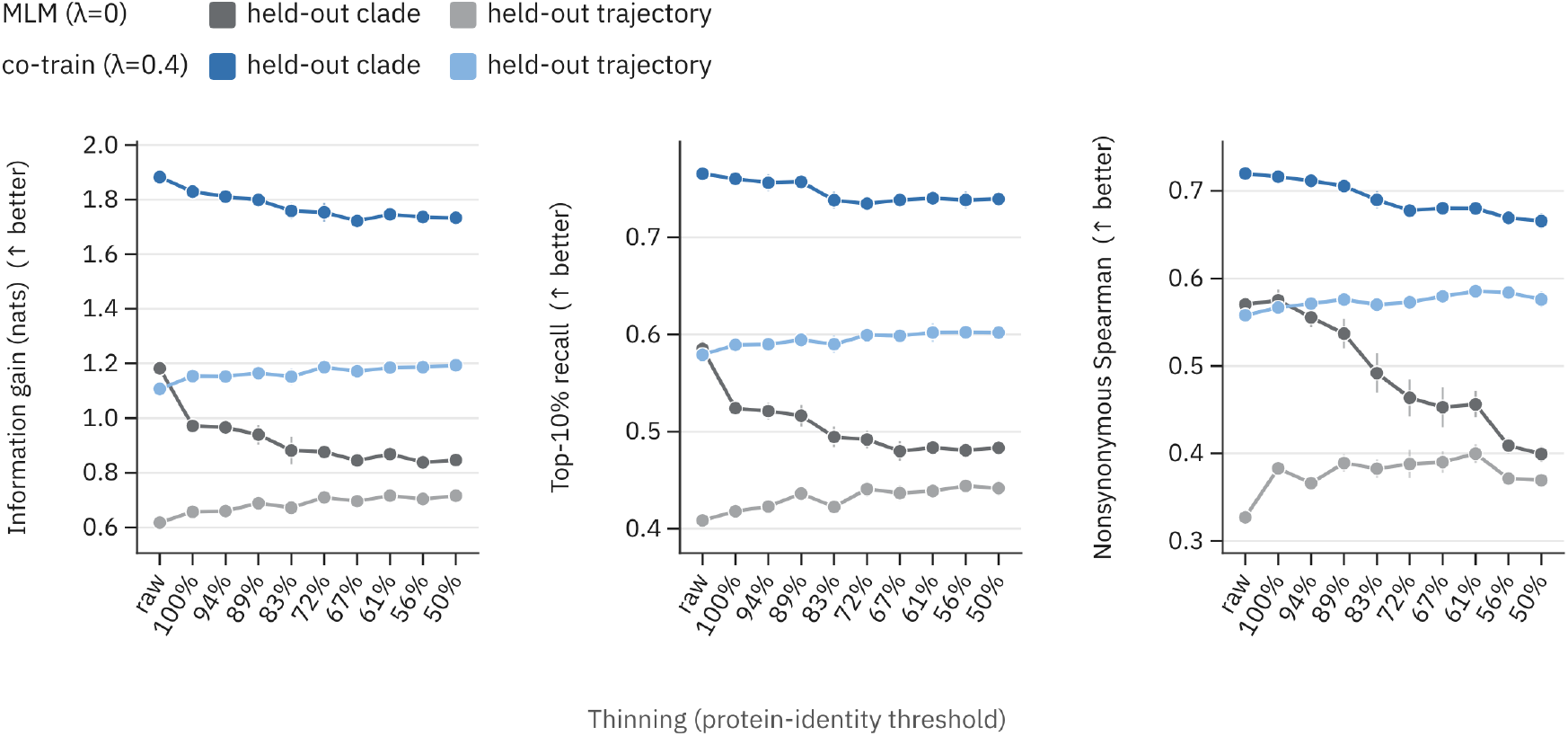
Co-training reduces the dependence on corpus thinning. Performance across the protein-identity thresholds in Figure S6, comparing pure masked language modeling (*λ* = 0) with co-training at *λ* = 0.4. The MLM sequence corpus is thinned, while the substitution training examples are retained in full. Panels show information gain over a uniform baseline, top-10% recall and nonsynonymous fitness Spearman. Points show means over training seeds, with error bars giving *±*1 s.d. Results are for simple and complex ligands combined, with information gain and top-10% recall scored on nonsynonymous substitutions.

## Supporting Methods

### Lattice protein folding

The folding and evolutionary models follow the lattice protein literature [26, 27]. Each protein folds in the presence of a fixed ligand, a short chain of amino acids occupying sites of the same lattice [70, 71]. The protein’s first residue is fixed at the origin, directly above the ligand, so binding depends on the shape of the fold rather than on diffusion. A conformation’s energy sums Miyazawa-Jernigan contact energies [68] over pairs of non-bonded protein residues on adjacent lattice sites, and over protein residues adjacent to ligand residues.

**Figure S10.**
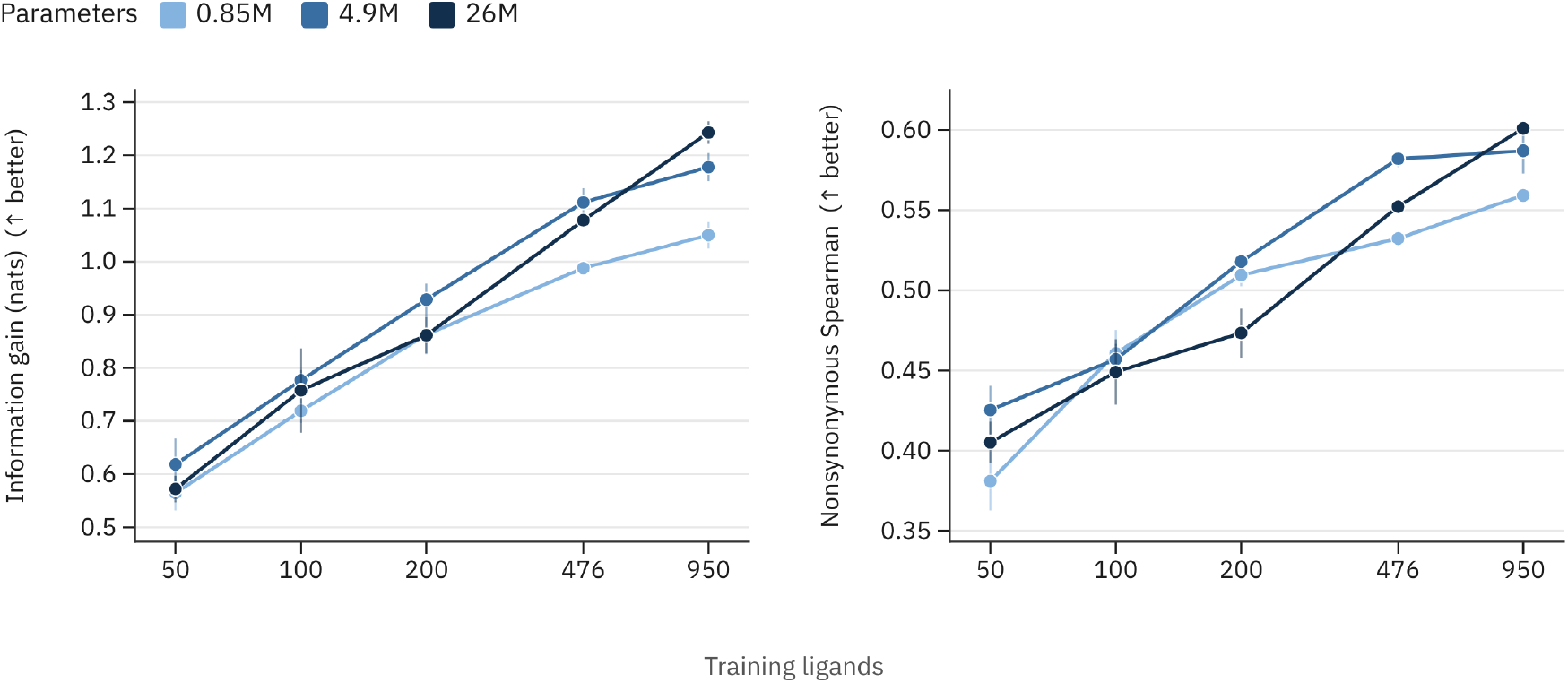
Scaling of model performance with training data and model size at fixed compute. Held-out performance of the *λ* = 0.4 co-training runs as a function of the number of training ligands and model size measured as parameter count. Training ligands are nested subsets scaling from 50 to 950, where 950 ligands represents 4.9M distinct amino acid sequences and 17.1M realized DNA substitutions. Every training stage runs for the same number of steps at each ligand count, and each run is scored at its best-validation checkpoint. Held-out clades and trajectories are evaluated on the 50 ligands shared by every subset. Held-out ligands are evaluated on 50 ligands never seen during training. Panels show information gain over a uniform baseline and Spearman correlation to true fitness of nonsynonymous mutations. Points show means over training seeds, with error bars giving *±*1 s.d. Results are for held-out trajectories, with information gain scored on nonsynonymous substitutions.

We enumerated every self-avoiding walk of the 18-residue chain that avoids the ligand’s sites, from 22.6 to 28.5 million conformations depending on the ligand’s shape. The native fold is the lowest-energy conformation, and 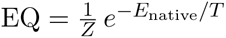 is its share of the Boltzmann ensemble, where *Z* sums *e^−E/T^* over all conformations. Conformations with fewer than four contacts within the protein, about 77% of the total, enter *Z* through a mean-field approximation [72]. Fitness is *f* = EQ *×* (*−*BE), where the binding energy BE sums the contact energies between the native fold and the ligand.

Each of the 1000 ligands defines its own fitness landscape, and each has an amino acid sequence drawn uniformly at random. The 500 simple ligands are straight chains of four residues in the row beneath the protein’s first residue. The 500 complex ligands, 125 of four residues and 375 of six, take shapes drawn at random from all lattice walks of their length, placed with their widest row directly beneath the protein’s first residue.

### Lattice protein evolution

Proteins evolve at the DNA level under origin-fixation dynamics [9]. At each step, we evaluate all 162 single-nucleotide mutations of the 54-nucleotide sequence, each with selection coefficient *s* = *f*_mutant_ *− f*_parent_. Mutations to stop codons are lethal. A mutation fixes with the haploid Kimura probability [8]

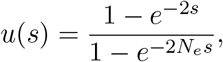

which tends to 1*/N_e_* as *s →* 0, so synonymous mutations fix at the neutral rate and neutral dN/dS is 1. For small *s*, *N_e_ u*(*s*) *≈ ϕ*(*γ*) with *γ* = 2*N_e_s*. The next substitution is drawn in proportion to *q*(*m*) *u*(*s*), where *q*(*m*) is the relative rate of the mutation’s type of nucleotide change.

**Figure S11.**
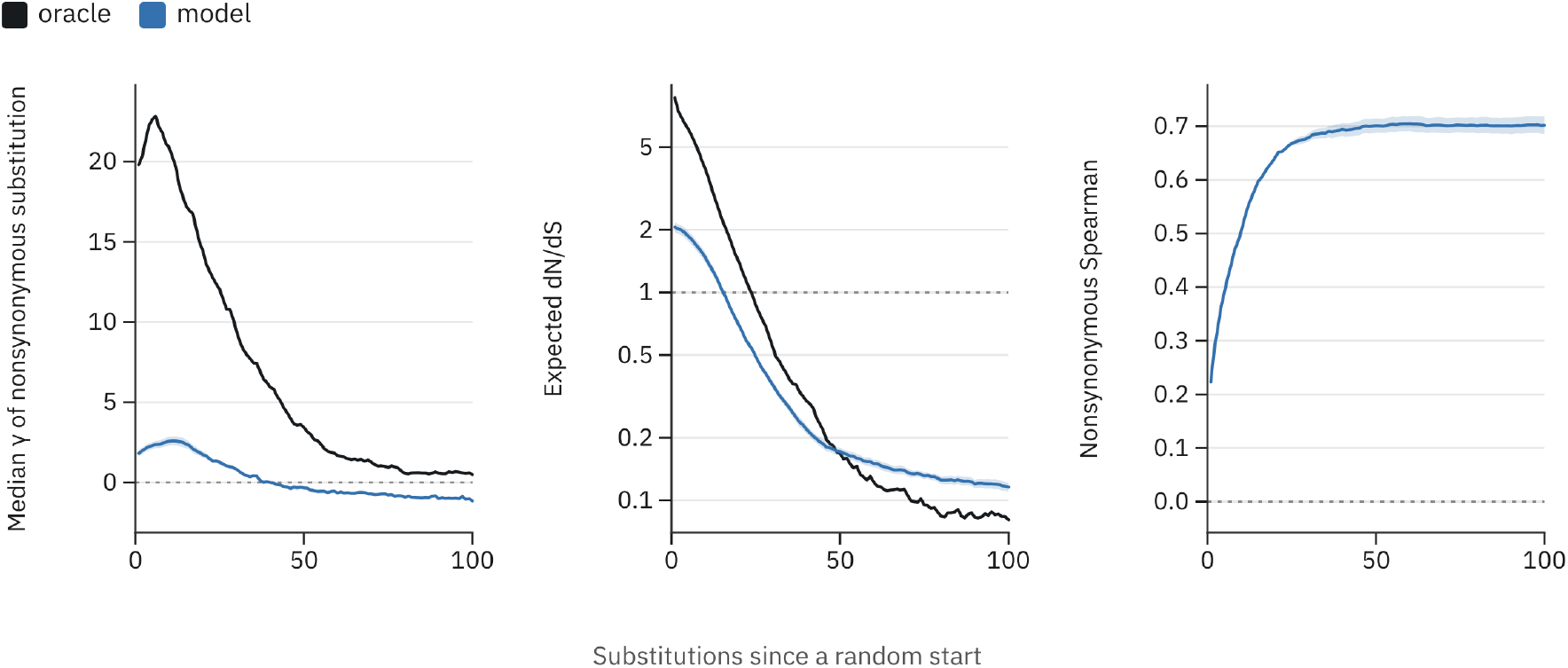
Selection along lineages climbing to a fitness peak. Each lattice protein lineage starts from a random sequence and evolves to bind to a fixed ligand. At each step, we summarize substitutions that occurred, including scaled selection coefficient *γ* of nonsynonymous substitutions (left), expected dN/dS based on distribution of selective effects (middle) and the mean Spearman correlation between the model’s *γ* and the true fitness effects across each sequence’s nonsynonymous mutations (right). Black lines show an oracle that knows the exact folded fitness landscape, the mutation spectrum and the fixation law. Blue lines show the *λ* = 0.4 co-trained model from above (4.9M parameters, MLM corpus thinned at 94% identity), with bands giving *±*1 s.d. over three training seeds. Each step pools 8 lineages per ligand over 50 ligands per evaluation group. Results are for held-out trajectories.

Each ligand has its own effective population size and mutation spectrum, drawn independently of its landscape. *N_e_* is drawn uniformly from *{*10, 15*, . . . ,* 50*}*. The spectrum gives relative rates *q* for the 12 directed nucleotide changes, built to resemble bacterial mutation spectra. Transitions exceed transversions by a factor drawn log-uniformly between 2 and 9, changes from G or C to A or T are elevated by a factor between 1 and 4, changes from C and from G differ by a strand asymmetry, and each rate carries a small lognormal jitter. Rates are normalized to a geometric mean of 1, since only their ratios matter. Each trajectory and each tree starts from its own sequence of random sense codons, redrawn if its fitness is negative.

On each landscape, we generated 1000 independent trajectories of 100 substitutions each. We also grew one tree per landscape for 100 steps under the same dynamics, using a branching process similar to a Yule process. At each step, each lineage stops with probability 0.05 and becomes a sampled tip. Each remaining lineage either splits into two daughter lineages, with probability 0.8, or continues as a single lineage. Each resulting lineage then takes one new substitution, drawn independently as above. To keep trees to a manageable size, whenever more than 70 lineages remain after a step, randomly chosen lineages stop as tips until 70 remain. After 100 steps, all remaining lineages become tips. Every branch thus carries exactly one substitution, and the training trees average about 11,000 branches and 5000 tips.

For each of the 950 training ligands, we held out about 10% of the tree’s branches as whole clades and 50 of its trajectories. The training corpus combines the tree’s remaining branches with 100 of its remaining trajectories, kept whole. For validation, we further set aside disjoint sub-clades of at least 20 nodes, covering about 10% of the remaining branches, and 10 of those 100 trajectories whole. We dropped training branches that share a parent with a held-out branch, so that no parent sequence appears both in training and in a held-out clade. This gave 17,087,194 training substitutions, about 9000 per ligand from its tree and 9000 from its trajectories, along with 1,955,321 validation substitutions and 1,042,713 substitutions in held-out clades. Each of the 50 held-out ligands contributes its 1000 trajectories, all held out.

### Bespoke transformer architecture

For the lattice experiments, we train a small encoder-only transformer from scratch. It reads the 18-residue protein through a vocabulary of the 20 amino acids and a mask token, with learned positional embeddings and returns a distribution over the 20 amino acids at each position. The model has six layers of width 256, four attention heads and a feed-forward width of 1024, with pre-layer normalization, GELU activations and no dropout, giving 4.9M parameters. Each attention layer applies layer normalization to its queries and keys before the dot product (QK-LayerNorm [73]), which bounds the attention logits. Both objectives read this output head: masked language modeling at masked positions and the wildtype-marginal log-odds *ℓ* at every position of the unmasked parent. A single global scale *κ* gives *γ* = *κℓ*. The model receives only the parent sequence and never sees the ligand, so any information about the fitness landscape comes from the sequence itself. The mutation spectrum comes from the same nucleotide mutation head used with empirical data, a two-layer transformer of width 128 that reads the 54-nucleotide parent and adds 0.6M parameters beyond the 4.9M of the protein model, here also with QK-LayerNorm. For the scaling experiments, the smaller and larger models have four layers of width 128 (0.85M parameters) and eight layers of width 512 (26M parameters), keeping 64 dimensions per attention head.

### Bespoke transformer training

We trained each model in two stages. The first stage trained a base model from scratch by masked language modeling alone (*λ* = 0). The second stage fine-tuned the base under *L* = (1 *− λ*) *L*_MLM_ + *λ L*_subst_, with a newly initialized mutation head, *κ* and optimizer state. Each stage ran 8343 steps, one pass over the 17.1M training substitutions at a batch size of 2048, and each step drew a separate batch of 2048 sequences for masked language modeling. The masked language modeling corpus consists of the training parent sequences, thinned within each ligand at a given protein-identity threshold, giving 2.06M amino acid sequences at 94%. In each sequence we selected each position for masking independently with probability 0.15, plus one position chosen at random so that at least one was always selected, or 3.55 of the 18 positions on average, about 20%. Unlike empirical training, we followed BERT in replacing 80% of selected positions with the mask token and 10% with a random amino acid, leaving 10% unchanged.

We used AdamW at a constant learning rate of 1.1 *×* 10*^−^*^2^, chosen by a one-epoch pilot over multiples of 10*^−^*^3^ 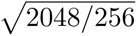 , with no warmup, weight decay of 10*^−^*^4^ and gradients clipped at norm 1. *κ* had its own learning rate of 3 *×* 10*^−^*^4^, with no weight decay. Training used fp32 weights with TF32 matrix multiplication and no dropout. The thinning experiment (Figure S6) reports base models after the first stage. Elsewhere, *λ* = 0 is a second stage of continued masked language modeling at matched compute. Models trained without substitutions have no signal to fit a mutation head, so we scored them with the fixed mutation head of a single substitution-only (*λ* = 1) model fine-tuned from a 94% base. We trained three replicates of each setting, with each fine-tune sharing its base’s seed and starting from the base’s final checkpoint. We saved checkpoints every 1000 steps and report each model at the checkpoint with the highest nonsynonymous information gain on validation substitutions. Each stage took about 45 minutes with two runs sharing an A100 40 GB GPU.

For the scaling experiments (Figure S10), each stage ran 25,029 steps, three passes over the 950-ligand corpus, and each fine-tune started from its base’s best-validation checkpoint. Learning rates for each model size came from the same pilot: 1.1 *×* 10*^−^*^2^ for the 4.9M and 26M models and 5.7 *×* 10*^−^*^3^ for the 0.85M model, whose fine-tunes ran at half that rate for stability.

